# Hybridization and Recombination Shape a Mosaic Phylogenetic History in New World Ratsnakes (Serpentes: Colubridae: Lampropeltini)

**DOI:** 10.64898/2026.12.15.774175

**Authors:** Jeffrey L. Weinell, Edward A. Myers, Sean M. Harrington, Dylan DeBaun, Frank T. Burbrink

**Affiliations:** Department of Herpetology, American Museum of Natural History, 200 Central Park West, New York, NY 10024, USA; Department of Biology, Austin Peay State University, 601 College Street, Clarksville, TN 37044, USA; Department of Herpetology, California Academy of Sciences, San Francisco, California, USA; INBRE Data Science Core, University of Wyoming, Laramie, Wyoming, USA; Department of Ecology and Evolutionary Biology, Princeton University, Princeton, New Jersey, USA

**Keywords:** meiotic recombination, introgression, hybridization, phylogenomic discordance, Serpentes, incomplete lineage sorting

## Abstract

Genome-scale datasets reveal extensive phylogenetic heterogeneity, but the processes governing the genomic distribution of alternative histories remain incompletely understood. Recombination may structure this variation through its interactions with linkage, selection, introgression, and incomplete lineage sorting. We investigated these relationships in Lampropeltini, a radiation of New World ratsnakes, using whole-genome data from 45 ingroup and seven outgroup species. Species trees inferred from 166,680 genomic-window trees and 21,452 protein-coding gene-region trees had identical topologies despite extensive discordance among local trees. Across 1-Mb windows, recombination rate was strongly associated with species-tree concordance at 22 of 54 branches; concordance decreased with recombination at 15 branches and increased at seven. Network analyses of five taxonomic subsets recovered six historical reticulations. Recombination was consistently associated with the relative support for alternative parental topologies at reticulations, whereas associations with other genomic predictors were less consistent. Increasing recombination was associated with greater odds of the major-parent topology at three reticulations and lower odds at the remaining three. These results show that alternative phylogenetic histories are nonrandomly distributed across Lampropeltini genomes and that recombination predicts their distribution. The direction of these associations varies among divergence and reticulation events, consistent with differences in lineage sorting and the evolutionary histories of introduced ancestry. Incorporating recombination and genomic context can help interpret discordance given a consistent species-tree topology.

---

Genome-scale datasets have transformed phylogenetic inference by enabling reconstruction of evolutionary history from thousands of loci (Delsuc et al. 2005). Recombination produces genomic regions with distinct genealogies that can differ from the species tree (Hudson 1983; Maddison 1997). Such variation can be extensive, particularly in rapidly diversifying clades (Suh et al. 2015; Bravo et al. 2019; Singhal et al. 2021; DeBaun et al. 2023; Stiller et al. 2024). The most frequent local topology may consequently differ from the species tree, complicating inference of species relationships (Degnan and Rosenberg 2006; Rosenberg 2013; Li et al. 2019; Jiang et al. 2024; Santos et al. 2025; Chan et al. 2026). Explaining the distribution of this variation over the genome is therefore central to understanding the phylogenetic history of a group.

Incomplete lineage sorting (ILS) and introgression are major biological sources of this genealogical discordance (Maddison 1997; Mallet et al. 2016; Hibbins and Hahn 2022). ILS is more likely when ancestral effective population sizes (*N*ₑ) are large and intervals between successive speciation events are short (Degnan and Rosenberg 2009). Introgression occurs with hybridization and backcrossing and on the subsequent retention of introduced ancestry through selection and genetic drift (Harrison and Larson 2014). Contact often occurs at environmental transitions or following range expansion and secondary contact (Barton and Hewitt 1985; Burbrink et al. 2024). Introduced alleles may be deleterious, beneficial, or effectively neutral, and their fate also depends on associations with other selected alleles.

Recombination modifies these associations and can therefore affect both lineage sorting and introgression. Background selection and selective sweeps reduce diversity at linked sites, with effects that generally extend farther in regions of low recombination. By weakening linked selection, higher recombination may maintain larger local ancestral effective population sizes and increase the probability of ILS (Pease and Hahn 2013). Recombination can also separate neutral or beneficial introduced alleles from linked deleterious alleles, allowing some ancestry to escape purging (Barton and Bengtsson 1986; Martin and Jiggins 2017; Schumer et al. 2018). Breaking introduced ancestry into smaller blocks can further slow their removal from the genome because each block carries fewer deleterious alleles and experiences weaker selection (Veller et al. 2023). These mechanisms predict greater retention of introduced ancestry in regions of higher recombination when selection acts against that ancestry.

The direction of the relationship nevertheless depends on the form and genetic architecture of selection. Selection favoring introduced alleles can increase the retention of linked ancestry in regions of low recombination (Duranton and Pool 2022). Relationships may also change as reproductive barriers develop. Barrier loci can contribute to isolation through genetic incompatibilities, divergent ecological adaptation, or mate preferences (Smadja and Butlin 2011; Ravinet et al. 2017; Wolf and Ellegren 2017). As these loci accumulate, associations among them can strengthen their combined resistance to gene flow (Barton and De Cara 2009). Early in divergence, more effective selection against introduced alleles in regions of high recombination may produce a negative relationship between recombination and introgression. As barrier effects become coupled, selection against linked ancestry may instead produce a positive relationship (Farleigh et al. 2026). These alternatives predict variation among divergence events in the direction of recombination-introgression associations, rather than a universal relationship.

Recombination-associated genomic features may also predict local genealogies. Recombination rates vary within and among chromosomes and are often elevated on smaller chromosomes and in gene-rich or GC-rich regions; associations with repeat density, substitution rate, and differences between sex chromosomes and autosomes are more variable (Stapley et al. 2017; Haenel et al. 2018; Schield et al. 2020). Chromosome size and type, gene density, GC content, substitution rate, and repeat density may therefore be associated with phylogenomic variation through their relationships with recombination. Evaluating these features together can help distinguish their statistical associations with local phylogenetic structure.

The New World ratsnake tribe Lampropeltini provides a system for testing these predictions across this radiation with a history of non-sister hybridization and gene flow. The group comprises 57 recognized species in nine genera distributed from Canada to northern South America, including cornsnakes, foxsnakes, and ratsnakes (*Pantherophis*), kingsnakes and milksnakes (*Lampropeltis*), gopher, pine, and bullsnakes (*Pituophis*), glossy snakes (*Arizona*), desert ratsnakes (*Bogertophis*), scarletsnakes (*Cemophora*), false ratsnakes (*Pseudelaphe*), long-nosed snakes (*Rhinocheilus*), and green ratsnakes (*Senticolis*) (Pyron and Burbrink 2009; Dahn et al. 2018; Uetz et al. 2026). Previous studies established a phylogenetic framework and documented contemporary gene flow or hybridization and historical introgression within the group (Bryson et al. 2007; LeClere et al. 2012; Chen et al. 2017; Burbrink and Gehara 2018; Burbrink et al. 2021, 2023, 2024). Lampropeltini thus permits comparisons among divergence and reticulation events within a shared genomic framework.

We combined 58 genome assemblies representing 45 Lampropeltini species and seven outgroup species with species-tree inference, network analyses, and recombination landscape estimation. We inferred species trees separately from genomic windows and protein-coding gene regions, quantified discordance among local trees, and examined quartet frequencies and phylogenetic informativeness to assess patterns consistent with ILS, introgression, and estimation error. Using a recombination map estimated for *Pantherophis obsoletus*, we tested whether local species-tree concordance was associated with recombination and whether these associations differed across the phylogeny. We then inferred historical reticulations and tested whether recombination predicted local support for their alternative parental topologies. We expected recombination to predict local phylogenetic structure, with the direction of associations varying among events because of differences in lineage sorting and the history of introduced ancestry. Finally, we evaluated genomic correlates of recombination and compared recombination with chromosome size and type, GC content, gene density, repeat density, and substitution rate as predictors of local phylogenetic structure.

## Materials and Methods

### Taxon Sampling and Genome Sequencing

We sampled whole-genome sequence data from 58 individuals representing 52 species, including 45 species from all nine Lampropeltini genera and seven outgroup species (Supplementary Table S1). Outgroups were *Coronella girondica*, *Elaphe carinata*, *E. climacophora*, *E. dione*, *Euprepiophis mandarinus*, *Oocatochus rufodorsatus*, and *Zamenis longissimus*, representing close relatives of Lampropeltini (Chen et al. 2017). We generated new PacBio HiFi assemblies for three individuals and Illumina assemblies for 50 individuals; the remaining five assemblies were previously available.

For *Rhinocheilus lecontei*, *Lampropeltis gentilis*, and *Bogertophis subocularis*, we extracted high molecular weight genomic DNA from frozen liver tissues stored in 95% ethanol using the Qiagen MagAttract HMW DNA Kit. Libraries were prepared using the SMRTbell Prep Kit v3.0 and Pippin HT and sequenced on a PacBio Revio SMRT Cell with a 24-hour run and binding kit v3 at the Arizona Genomics Institute, University of Arizona. For Illumina sequencing, we extracted DNA from frozen liver or muscle tissues stored in 95% ethanol or nucleic acid preservation buffer (Camacho-Sanchez et al. 2013) using Qiagen DNeasy Blood & Tissue kits. We prepared dual-indexed libraries with an approximately 300-bp mean fragment size using the NEBNext Ultra II FS DNA Library Prep Kit for Illumina. Pools of 14 libraries were multiplexed on a lane of an Illumina NovaSeq X Plus S4 PE150 system at the North Texas Genome Center, Arlington, Texas.

### Genome Assembly and Alignment

#### Initial processing of Illumina reads

We assessed read quality using FastQC (Andrews 2010). We used Trimmomatic v0.39 (Bolger et al. 2014) to remove adapters and three bases from each read end, then used bbsplit from BBMap v35.85 (Bushnell 2014) to remove reads matching a database of common contaminants in Illumina datasets (Laurence et al. 2014; Hutter et al. 2022).

#### Assembly annotation and quality assessment

We assembled Illumina reads using the reference-guided iterative mapping approach in pseudo-IT v3.1.1 (Sarver et al. 2017). In the first iteration, we mapped reads to the *Arizona occidentalis* reference assembly (GCA_022577455.1) using BWA-MEM in BWA v0.7.17 (Li 2013) and called genotypes using HaplotypeCaller in GATK v4.4 (McKenna et al. 2010). Using bcftools filter in BCFtools v1.17 (Danecek et al. 2021), we set calls to missing when read depth was <5 or> 60, mean mapping quality was < 30, or positions lay between indels separated by < 6 bp. We excluded indel variants using GATK SelectVariants and generated consensus sequences using bcftools consensus.

In the second and final iteration, reads were mapped to the first-iteration consensus sequences using the same approach, but indel variants were retained. We generated a BED mask for missing-genotype positions in the second-iteration consensus using liftOver from UCSC liftOver v447 (Hinrichs et al. 2006). We then created soft-masked and hard-masked assembly versions using the consensus sequences, BED mask, and bedtools maskfasta in BEDTools v2.31 (Quinlan and Hall 2010).

We assembled PacBio HiFi reads de novo using hifiasm v0.19.7 (Cheng et al. 2021). Primary contig assemblies were used as the final assemblies for *L. gentilis* and the eastern *R. lecontei* lineage. For *B. subocularis*, we also assembled and mate-pair scaffolded Illumina reads using SOAPdenovo2 v2.40 (Luo et al. 2012), with *K* = 31. We combined these scaffolds with the hifiasm contigs using SAMBA (Zimin and Salzberg 2022) in MaSuRCA v4.1.0 (Zimin et al. 2013), with a minimum overlap of 5,000 bp and maximum overhang of 1,000 bp.

We classified repetitive sequences in each assembly using RepeatModeler v2.0.1 with LTRStruct (Flynn et al. 2020). We combined the resulting libraries with Tetrapoda sequences from the Repbase RepeatMasker Edition (Jurka et al. 2005), the supplemental Tetrapoda dataset from Dfam v3.3 (Wheeler et al. 2013; Storer et al. 2021), and the curated BovB/CR1 LINE, known snake repeat, and unknown snake repeat libraries provided as files S15-S17 by Card et al. (2019). After removing duplicate sequences, we annotated and soft-masked repeats using RepeatMasker v4.1.2-pl (Smit et al. 2013).

We assessed assembly completeness using BUSCO v5.8 (Simão et al. 2015) and the sauropsida_odb10 dataset of 7,480 conserved single-copy orthologs. We summarized the percentage of complete BUSCOs and used linear regression to test its association with assembly repeat content.

#### Whole-genome alignment

We aligned the 58 genomes using Progressive Cactus in Cactus v2.8.2 (Armstrong et al. 2020). Before alignment, we soft-masked sites flagged during short-read assembly using bedtools maskfasta. To construct a guide tree, we extracted BUSCO loci present in at least four genomes using SeqKit v2.7 (Shen et al. 2024), aligned them using MAFFT v7.525 (Katoh and Standley 2013), inferred locus trees using IQ-TREE v2.3 (Minh et al. 2020b), and inferred a species tree using ASTRAL v5.7.8 (Zhang et al. 2018). *Euprepiophis mandarinus* was designated as the outgroup following Chen et al. (2017).

We converted the resulting Hierarchical Alignment Format file to Multiple Alignment Format using cactus-hal2maf, with the *Pantherophis alleghaniensis* × *P. obsoletus* hybrid assembly PanAll1 (GCA_030052795) as the reference (Burbrink et al. 2023). We then hard-masked zero-coverage sites identified during assembly using the corresponding BED masks.

#### Genomic window and gene region datasets

We generated two datasets from the Cactus alignment: nonoverlapping 10-kb reference windows and regions annotated as protein-coding genes. We defined 10-kb intervals in PanAll1 using BEDTools v2.31.1 and extracted their aligned orthologous sequences using taffy view in taffy v1.0 (Paten and Hickey 2024). For the gene-region dataset, we converted the PanAll1 annotation GTF file (Burbrink et al. 2023) to a BED file of gene intervals and extracted the corresponding alignments using taffy view. We refer to this second dataset as protein-coding gene regions because the intervals were defined by annotated genes rather than explicitly by coding sequences.

We excluded the PanAll1 individual from both phylogenomic datasets because of its known hybrid origin (Burbrink et al. 2023), while retaining its assembly as the coordinate reference. We removed zero-coverage alignment sites and excluded alignments containing < 4 individuals, < 1,000 sites, or < 10 parsimony-informative sites.

### Species Trees and Phylogenomic Discordance

For each retained 10-kb window or gene-region alignment, we used IQ-TREE v2.3 (Minh et al. 2020b) with options “-m MFP -T AUTO” to infer the best-fit substitution under the Bayesian Information Criterion model using ModelFinder (Kalyaanamoorthy et al. 2017) and infer a maximum-likelihood tree under the selected model. We inferred separate species trees from the 10-kb window trees and gene-region trees using ASTRAL v5.7.8 consistent with the multispecies coalescent (MSC; Zhang et al. 2018). Following evidence for distinct lineages, we treated *Pituophis catenifer annectens*, *P. c. pumilus*, and *P. c. sayi* separately, as well as *Senticolis triaspis triaspis* and *S. t. intermedia* (Bryson et al. 2011; Roth-Monzón et al. 2021). We also treated *R. lecontei* AMNH R-177748 from Reeves County, Texas, and AMNH R-502405 from Pima County, Arizona, as separate lineages (Myers et al. 2017; Dahn et al. 2018; Myers et al. 2019b).

To quantify phylogenomic discordance from the species tree, we calculated normalized Robinson-Foulds distances (nRF) between the species tree and each 10-kb window tree with complete taxon sampling using RF.dist in phangorn v2.11.1 (Robinson and Foulds 1981; Schliep 2011; Schliep et al. 2017). nRF ranges from 0 for identical topologies to 1 for trees sharing no internal bipartitions. We additionally estimated gene concordance factors (gCFs) for each species-tree branch using the 123,060 trees with complete taxon sampling from the full dataset of 166,680 10-kb window trees and IQ-TREE v2.3 (Minh et al. 2020a). A gCF is the percentage of trees containing a given species-tree bipartition. We used genome-wide gCF < 1/3 as a descriptive threshold for low concordance; this threshold is not a formal test of the MSC or a general null expectation for full-tree bipartitions. We calculated 1-Mb gCF as the percentage of decisive constituent 10-kb window trees containing the focal bipartition.

To assess whether ILS alone can explain the observed phylogenomic discordance from the species tree, we used a quartet-based approach (Pease et al. 2018; Springer et al. 2020). Each internal branch of an unrooted species tree defines four taxon sets and three possible quartet resolutions. Under the ILS-only MSC, the concordant resolution is expected to be the most frequent for a positive-length branch, and the two discordant resolutions have equal expected frequencies (Pamilo and Nei 1988). Asymmetry among discordant quartet topologies suggests a non-ILS explanation such as introgression or phylogenetic estimation error. We obtained concordant and discordant quartet frequencies from 10-kb window trees using quartetTableParallel, quartetTableResolved, and estimateEdgeLengths in MSCquartets v3.2 (Rhodes et al. 2021; Allman et al. 2025). We summarized discordant-topology asymmetry using Quartet Differential (QD), which ranges from 0 for complete asymmetry to 1 for equal discordant frequencies (Pease et al. 2018).

For each 10-kb window alignment, we quantified alignment informativeness using the number of parsimony-informative sites (PIS) calculated with AMAS v1.0 (Borowiec 2016). We calculated 1-Mb mean nRF as the arithmetic mean of 10-kb window nRF. For each 1-Mb interval, we averaged PIS counts across the constituent 10-kb alignments with complete taxon sampling. We regressed 1-Mb nRF against 1-Mb average PIS and 1-Mb gCF at each internal branch against 1-Mb PIS using lm in the R stats package (R Core Team 2022). We considered a negative nRF-PIS association or a positive gCF-PIS association with adjusted *R*² ≥ 0.10 and *P* < 0.01 to be consistent with a contribution of limited phylogenetic information to discordance. These associations do not isolate estimation error from biological processes that covary with informativeness.

Hybrid compatibility generally declines with parental divergence (Edmands 2002; Abbott et al. 2013), whereas the amount and reliability of phylogenetic signal also vary through time. We therefore tested associations of gCF and QD with species-tree node age and the length of the branch immediately ancestral to each node in millions of years using linear regression. We estimated node ages using RelTime (Tamura et al. 2018) in MEGA v11.0.13 (Tamura et al. 2021), the inferred species-tree topology, and 100,000 sites randomly sampled from the 10-kb alignments. Analyses used a general time-reversible model with invariant sites and five discrete gamma rate categories, local clocks with a maximum relative rate ratio of 20, and three fossil calibrations (Supplementary Table S2).

Finally, we tested whether recombination predicted discordance by regressing nRF against recombination rate at both 10-kb and 1-Mb scales and branch-specific gCF against recombination rate at the 1-Mb scale. For the 1-Mb analyses, we averaged constituent 10-kb estimates within each 1-Mb interval. Recombination estimates were derived from *P. obsoletus* as described below. These comparisons assess associations with a contemporary map from one species rather than directly estimating ancestral recombination landscapes.

### Recombination Landscape Estimation

We estimated the *P. obsoletus* recombination landscape using sequence data from four individuals (Supplementary Table S1) and ReLERNN v1.0.0 (Adrion et al. 2020). We trimmed adapters, mapped reads to PanAll1, called variants using bcftools mpileup (Danecek et al. 2021), and retained biallelic SNPs. Calls with depth <5 or> 60 were set to missing.

We simulated training data using ReLERNN_SIMULATE with a mutation rate of 4 × 10⁻⁹ mutations per base per generation, following Hoge et al. (2024), and a generation time of four years (https://animaldiversity.org/accounts/Pantherophis_obsoletus/). After training, we predicted rates using ReLERNN_PREDICT and obtained bootstrap bias correction and 95% confidence intervals using ReLERNN_BSCORRECT. ReLERNN estimates were produced in 16-kb windows. We mapped these estimates to the predefined 10-kb reference intervals by averaging overlapping estimates in proportion to the number of overlapping base pairs, using GenomicRanges (Lawrence et al. 2013).

### Genomic Correlates of Recombination

We tested associations between 10-kb recombination rate and chromosome type (autosome or Z chromosome) using multinomial logistic regression in multinom from nnet v7.3.21 (Venables and Ripley 2002). We also regressed chromosome-wide mean recombination rate against chromosome size using lm. Chromosome sizes were obtained from the PanAll1 assembly report. PanAll1 was scaffolded using the *Thamnophis elegans* assembly rThaEle1.pri (Rhie et al. 2021), as described by Burbrink et al. (2023). *Thamnophis elegans* chromosomes decrease more continuously in size than the distinct macrochromosome and microchromosome classes found in many snakes (Srikulnath et al. 2021; Ludington et al. 2023).

We calculated GC content from the window alignments at 10-kb and 1-Mb scales using SeqKit v2.7 and csvtk v0.31 (Shen et al. 2024; Shen 2025). We quantified gene density as the number of annotated protein-coding genes overlapping each interval using bedtools intersect and the PanAll1 annotation (Burbrink et al. 2023). We quantified repeat density as the number of bases annotated as repetitive within each interval using bedtools intersect -wo and the same reference annotation. For windows with complete species sampling, we calculated window-wide substitution rate in substitutions per year as the sum of window-tree branch lengths in substitutions per site, multiplied by alignment width in sites, and divided by the sum of species-timetree branch lengths in years. We used linear regression to assess associations of these variables with recombination with *P* < 0.01 as the significance criterion and adjusted *R*² to describe association strength. We designated associations with adjusted *R*² ≥ 0.10 as strong and those below this threshold as weak. We used the sign of Pearson’s *r* to describe direction. These thresholds are descriptive criteria for comparing patterns across analyses.

### Species Network Inference

We inferred level-1 phylogenetic networks using SNaQ v0.1.0 (Solís-Lemus and Ané 2016) in PhyloNetworks v0.16.4 (Solís-Lemus et al. 2017). We calculated quartet concordance factors from genomic-window trees and inferred networks with zero to five reticulations for each of five taxonomic subsets. Subsets comprised (1) one randomly selected species per genus, (2) all sampled *Pantherophis*, (3) all sampled *Pituophis*, (4) *Lampropeltis* group 1, and (5)

*Lampropeltis* group 2. The two *Lampropeltis* subsets corresponded to the earliest split within the genus. *Lampropeltis* group 1 contained *L. californiae*, *L. calligaster*, *L. extenuata*, *L. getula*, *L. holbrooki*, *L. nigra*, *L. occipitolineata*, *L. rhombomaculata*, and *L. splendida*. Group 2 contained *L. abnorma*, *L. alterna*, *L. annulata*, *L. elapsoides*, *L. gentilis*, *L. knoblochi*, *L. mexicana*, *L. micropholis*, *L. multifasciata*, *L. polyzona*, *L. pyromelana*, *L. ruthveni*, *L. triangulum*, *L. webbi*, and *L. zonata*. Network analyses were conducted separately for the five subsets; the combined supernetwork summarizes their inferred reticulations.

We assessed network adequacy using the goodness-of-fit approach of Cai and Ané (2021) in QuartetNetworkGoodnessFit.jl (Ané 2023). We compared observed quartet concordance factors and counts of outlier quartets with expectations simulated under the multispecies network coalescent, using 1,000 simulations for each candidate network. We treated *P* < 0.05 as evidence of inadequate fit. Within each taxonomic subset, we selected the candidate with the highest goodness-of-fit among those with *P* > 0.05.

### Genomic Predictors of Reticulation Associated Topologies

We assessed concordance of each 10-kb window tree with the alternative major-parent and minor-parent topologies at each reticulation using IQ-TREE v3.0.1 (Wong et al. 2026). We then counted concordant trees within nonoverlapping 1-Mb intervals. The major- and minor-parent topologies represent the topologies expected for the respective parental ancestries inferred from the networks, assuming no ILS and no phylogenetic error. Local support for either topology is not a direct estimate of parental ancestry.

Using linear regression, we related the fraction of 10-kb window trees supporting each parental topology within 1-Mb intervals to recombination rate, GC content, gene density, repeat density, substitution rate, and chromosome size. Recombination and substitution for 1-Mb intervals were the means of their constituent 10-kb values. We assessed association strength using the criteria defined above.

We also fitted multinomial logistic regression (MLR) models to 10-kb trees, with major-parent, minor-parent, and other topologies as response categories and minor-parent topology as the reference category. Candidate models included one to seven predictors drawn from recombination rate, chromosome type, chromosome size, gene density, repeat density, GC content, and substitution rate (Supplementary Tables S3–S6). Continuous predictors were standardized to z-scores to facilitate comparisons among coefficients (Schielzeth 2010). For these predictors, an odds ratio therefore describes the change in relative odds associated with a one-standard-deviation increase.

We fitted each model to 100 bootstrap samples of 5,000 randomly sampled 10-kb windows and obtained model-averaged coefficients by full averaging, including zero coefficients for models in which a predictor was absent (Galipaud et al. 2017). We exponentiated coefficients to express effects as odds ratios (ORs) and treated a 95% confidence interval excluding 1 as evidence of an association (Szumilas 2010). We evaluated whether recombination was consistently associated with topology across the six reticulations and compared its effects with those of the other genomic predictors.

## Results

### Genome Assemblies and Phylogenomic Datasets

Of the 53 new assemblies, 46 contained > 90% complete BUSCOs. Across all new assemblies, completeness averaged 90.8% (median 92.6%; range 45.8–93.5%). The seven assemblies below 90% were eastern *R. lecontei* (45.8%), *B. subocularis* (69.9%), *L. micropholis* (86.6%), *L. getula* (88.0%), *L. mexicana* (88.8%), *P. quadrivittatus* (89.6%), and *L. triangulum* (89.9%). Repeats comprised 38.7–55.4% of assemblies (mean 46.0%; median 45.9%). Repeat content was not significantly associated with BUSCO completeness (adjusted *R*² = 0.01, *P* = 0.20). BUSCO completeness and assembly repeat composition are summarized in Supplementary Tables S7 and S8, respectively.

The window dataset contained 166,680 alignments with 4–57 individuals per alignment (median 57), 1,000–14,028 sites (median 10,718), 0.12–54.0% variable sites (median 16.8%), 0.1–43.2% parsimony-informative sites (median 7.5%), and 0.5–97.1% missing data (median 22.0%). Alignment lengths could exceed 10 kb because intervals were defined in reference coordinates and contained insertions in other genomes or deletions in the reference. The gene-region dataset contained 21,452 alignments with 4–57 individuals (median 57), 1,001–426,196 sites (median 15,589), 0.24–66.2% variable sites (median 17.1%), 0.1–54.3% parsimony-informative sites (median 7.6%), and 0.1–95.8% missing data (median 21.0%).

### Genomic Correlates of Recombination

Recombination rate was lower on larger chromosomes (adjusted *R*² = 0.37, *P* < 0.01) and on the Z chromosome relative to autosomes (chromosome-type OR = 0.12, 95% CI 0.12–0.13; Supplementary Table S9). Across 10-kb windows, recombination was positively but weakly associated with GC content (adjusted *R*² = 0.08, *P* < 0.01), gene density (adjusted *R*² < 0.01, *P* < 0.01), and substitution rate (adjusted *R*² < 0.01, *P* < 0.01). Its association with repeat density was negative and weak (adjusted *R*² < 0.01, *P* < 0.01). Thus, the strongest of these reported associations occurred at the chromosome scale.

### Species Trees and Phylogenomic Discordance

Species trees inferred from window trees and gene-region trees had identical topologies (Figs. 1, S1). The 123,060 window trees with complete taxon sampling shared an average of 51% of the species-tree internal bipartitions (mean nRF = 0.49) and represented 123,058 unique topologies. Branch-specific, genome-wide gCF (calculated from 10-kb windows) was positively associated with branch length (adjusted *R*² = 0.56, *P* < 0.01) but not significantly associated with node age (*P* > 0.01). Fifteen of 54 branches had genome-wide gCF < 1/3: 10 within *Lampropeltis*, one within *Pantherophis*, one within *Pituophis*, and the branches associated with the most recent common ancestors of *Lampropeltis* and *Rhinocheilus*, *Lampropeltis* and *Arizona*, and *Oocatochus*, *Coronella*, and *Elaphe* (Fig. S2). QD ranged from 0.42 to 1.00 (mean 0.84). At the *P* < 0.01 significance criterion, QD was not significantly associated with node age (adjusted *R*² < 0.01, *P* = 0.35), length of the branch immediately ancestral to each node (adjusted *R*² = 0.01, *P* = 0.20), or coalescent branch length (adjusted *R*² = 0.09, *P* = 0.02; Supplementary Table S10).

**Figure 1.**
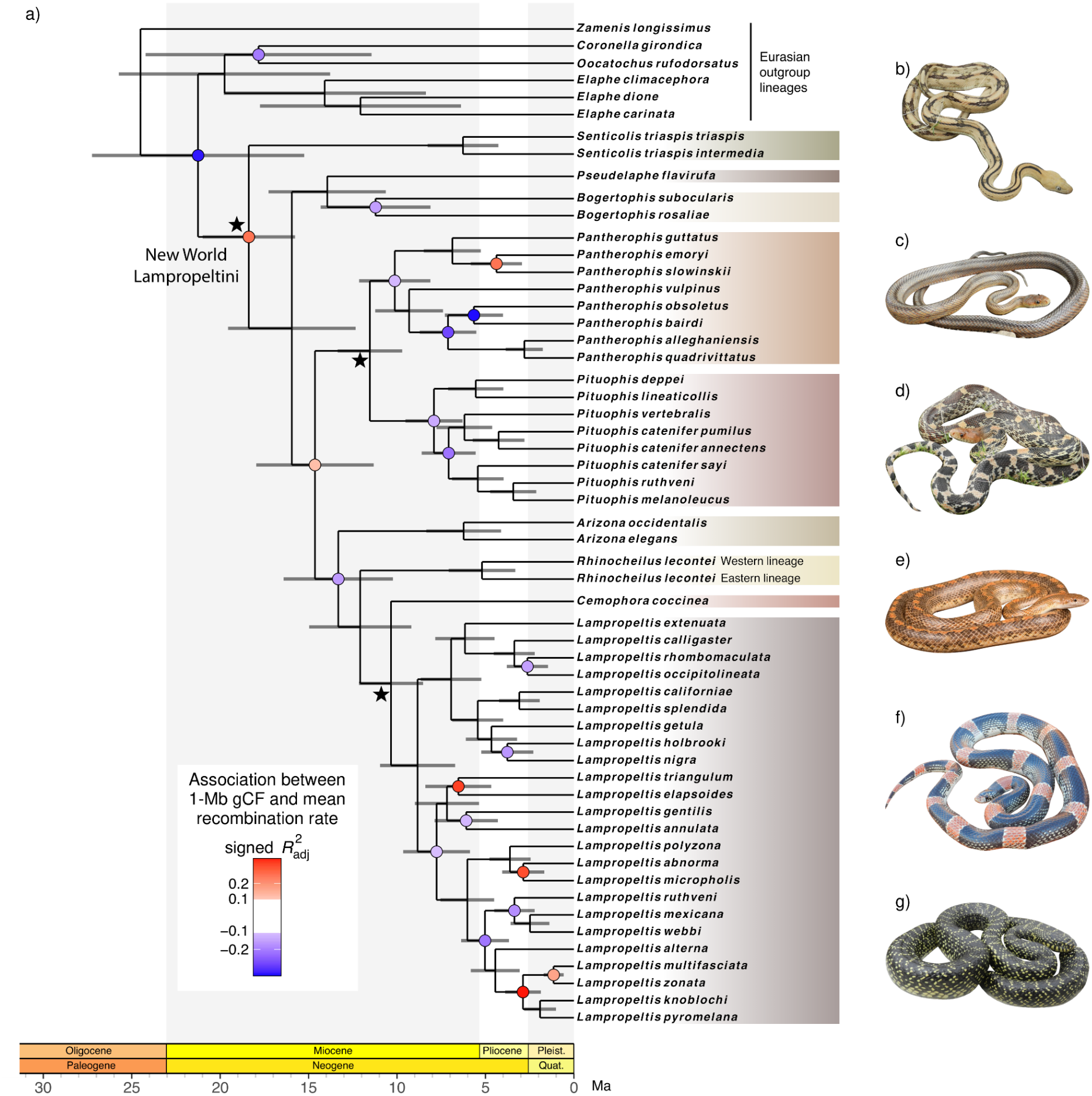
(a) Timetree estimated using the ASTRAL species-tree topology (Fig. S1), three node-age calibrations based on fossil ages node ages are indicated by black stars (Supplementary Table S2), and 100,000 sites randomly sampled from the genomic-window alignments. Local posterior probability = 1 at every node, indicating robust branch support. Horizontal bars indicate 95% confidence intervals for node ages, and stars identify calibrated nodes. Node circles mark branches whose 1-Mb gene concordance factor (gCF) was strongly associated with the *Pantherophis obsoletus* recombination map (adjusted *R*² ≥ 0.10, *P* < 0.01). Circle color represents signed adjusted *R*², with the sign taken from the slope of the association; *R*² itself is nonnegative. Snake photographs (b–g) include (b) *Bogertophis subocularis*, (c) *Pantherophis bairdi*, (d) *Pituophis catenifer*, (e) *Arizona elegans*, (f) *Rhinocheilus lecontei*, and (g) *Lampropeltis holbrooki*; (b–d, f–g) photographed by Edward A. Myers and (e) by Kyle Elmore.

Across 1-Mb intervals, mean nRF was not significantly associated with mean PIS (adjusted *R*² < 0.01, *P* = 0.15), which does not suggest an overall decrease in whole-tree discordance with greater informativeness. At individual branches, however, 1-Mb gCF was strongly positively associated with 1-Mb PIS at 12 of 54 branches (22%; *P* < 0.01 for all 12 branches; adjusted *R*² = 0.1–0.27; Fig. S3; Supplementary Table S11). Limited phylogenetic information may therefore contribute to discordance at some branches, although these associations do not establish its relative contribution.

Mean nRF was weakly positively associated with mean recombination rate (adjusted *R*² = 0.04, *P* < 0.01). Branch-specific 1-Mb gCF was strongly associated with mean recombination rate at 22 of 54 branches (41%; maximum adjusted *R*² = 0.35; Fig. 1; Supplementary Table S12). Among these 22 branches, gCF decreased with increasing recombination at 15 (68%) and increased at seven (32%). Both positive and negative associations occurred within *Pantherophis* and *Lampropeltis* (Fig. 1). These differences are consistent with variation among branches in the processes generating discordance, but the associations alone do not distinguish ILS, introgression, and estimation error.

### Historical Reticulation

Network analyses of the five taxonomic subsets recovered six reticulations involving descendants *Pituophis vertebralis* (PVRT), *Pantherophis guttatus* (PGUT), *P. obsoletus* (POBS), *Lampropeltis annulata* (LANN), *L. polyzona* (LPOL), and the *L. mexicana*-*L. ruthveni*-*L. webbi* clade (LMRW; Figs. 2–3). PVRT was recovered in the *Pituophis* analysis, PGUT and POBS in the *Pantherophis* analysis, and LANN, LPOL, and LMRW in the *Lampropeltis* group 2 analysis. The composite supernetwork combines these reticulations from the separately inferred subset networks (Figs. 2–3). Alternative major- and minor-parent topologies associate these reticulation descendants with different species or clades (Figs. 2–3).

**Figure 2.**
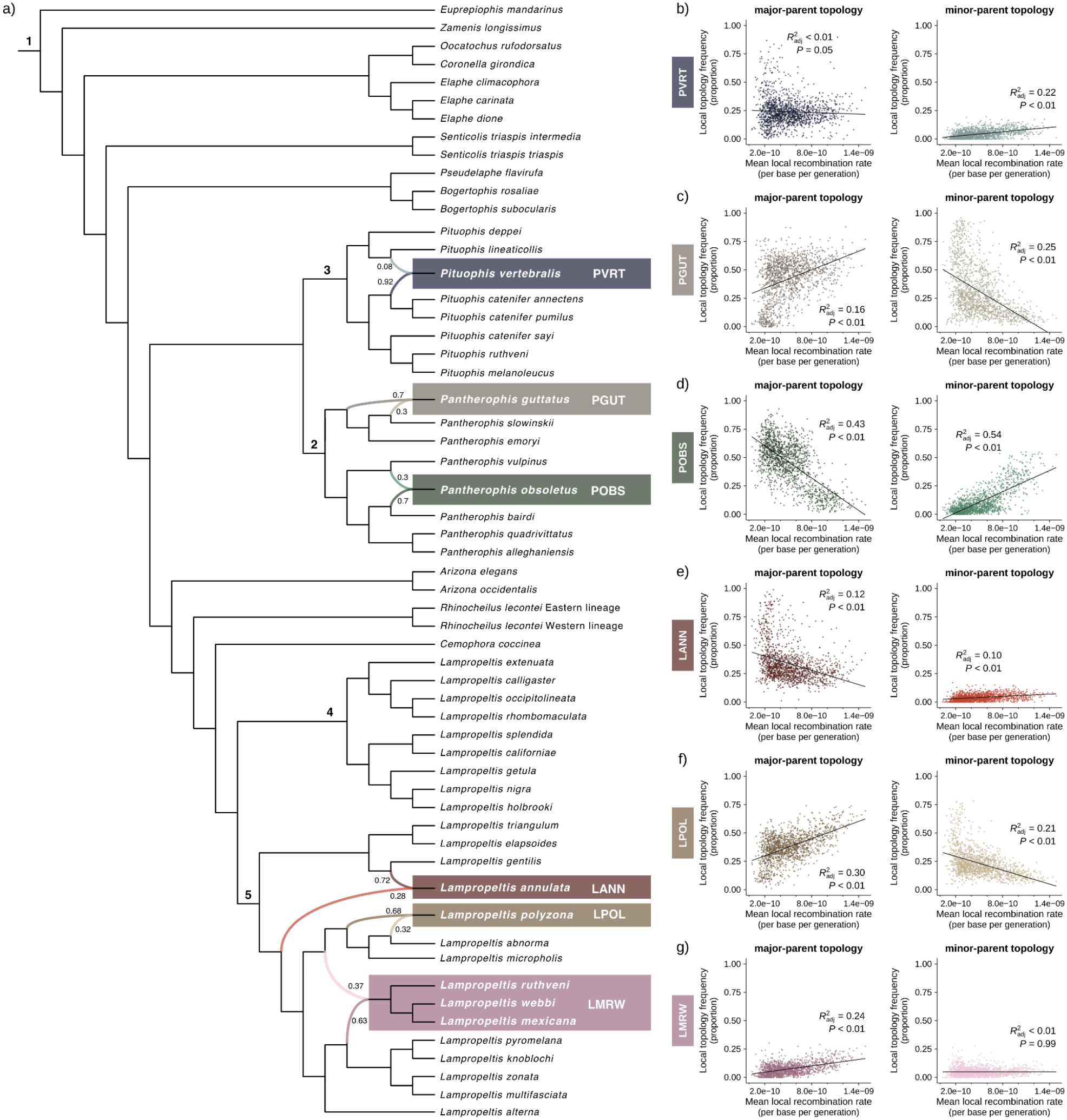
(a) Composite phylogenetic supernetwork and (b–g) associations between recombination and parental-topology frequencies. (a) The supernetwork combines reticulations from five separately inferred taxonomic-subset networks; bold node numbers identify the analyzed subsets. Reticulation labels identify associated descendants: PVRT, *Pituophis vertebralis*; PGUT, *Pantherophis guttatus*; POBS, *P. obsoletus*; LANN, *Lampropeltis annulata*; LPOL, *L. polyzona*; and LMRW, the *L. mexicana*-*L. ruthveni*-*L. webbi* clade. Curved edges show parental connections and are annotated with estimated network inheritance proportions. (b–g) Fraction of 10-kb window trees supporting major-parent topology or minor-parent topology within a 1-Mb interval plotted against the mean *P. obsoletus* recombination rate for that interval. Lines show fitted linear relationships; adjusted *R*² and *P*-values are provided for each comparison. Parental-topology frequencies are not direct estimates of local ancestry proportions.

**Figure 3.**
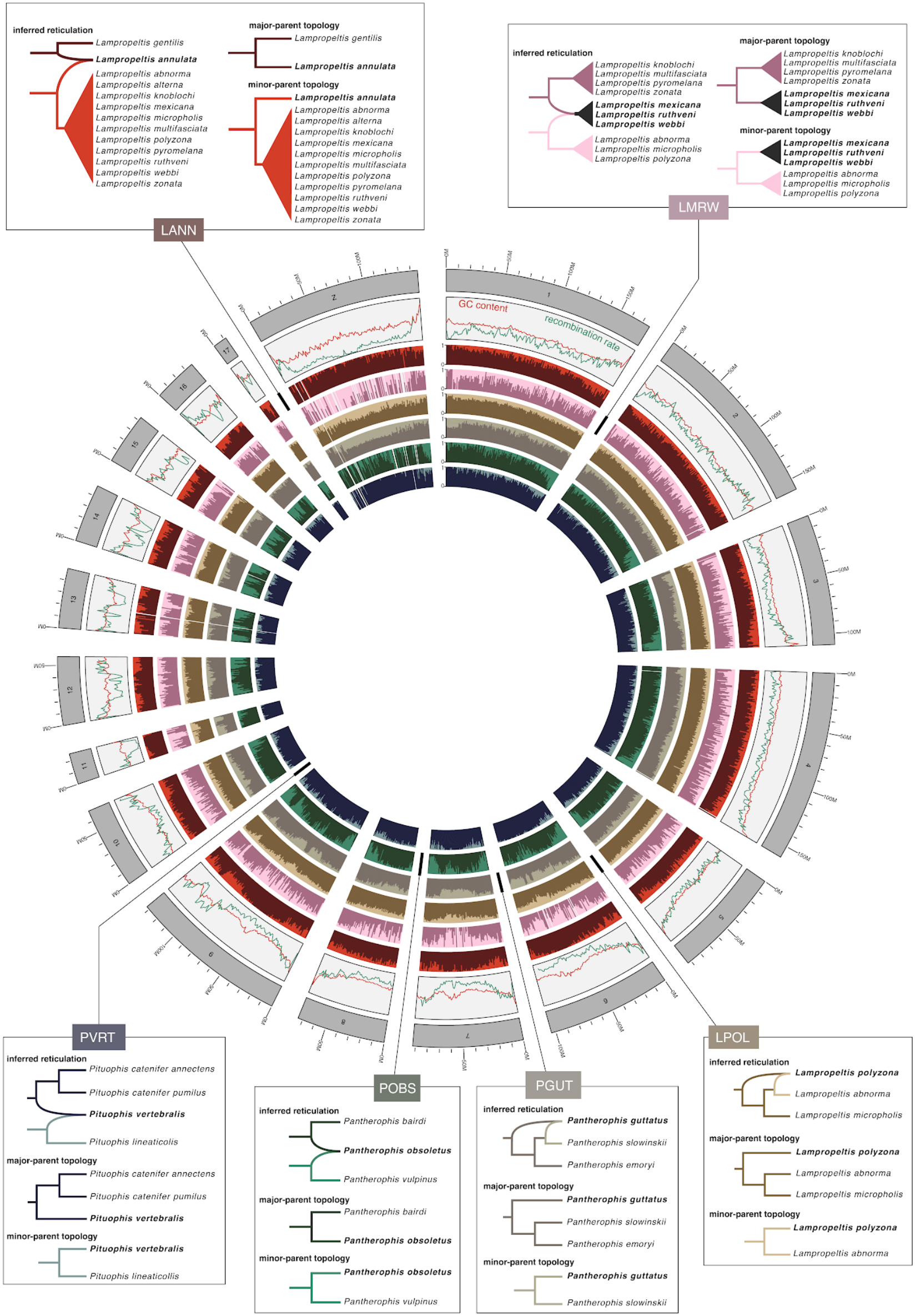
Genomic distribution of recombination and support for reticulation-associated topologies. The outermost gray ring shows relative sizes of autosomes 1–17 and the Z chromosome in the hybrid *Pantherophis alleghaniensis* × *P. obsoletus* reference assembly (PanAll1). The next ring shows alignment GC content (red) and estimated *P. obsoletus* recombination rate (blue-green). From outside inward, the six bar-plot rings show reticulations identified by their descendants: PVRT, *Pituophis vertebralis*; PGUT, *Pantherophis guttatus*; POBS, *P. obsoletus*; LANN, *Lampropeltis annulata*; LPOL, *L. polyzona*; and LMRW, the *L. mexicana-L. ruthveni-L. webbi* clade. Bars represent the relative fractions of retained 10-kb trees within each 1-Mb interval supporting the major-parent (darker) and minor-parent (lighter) topologies. Insets show the inferred reticulations and the alternative topologies used for scoring.

### Recombination and Reticulation Associated Topologies

Recombination rate was associated with local topology at all six reticulations. A one-standard-deviation increase in recombination was associated with greater odds of the major-parent topology than the minor-parent topology at LPOL (OR = 1.22, 95% CI 1.13–1.32), LMRW (OR = 1.17, 95% CI 1.01–1.42), and PGUT (OR = 1.28, 95% CI 1.19–1.37). The corresponding odds decreased at POBS (OR = 0.60, 95% CI 0.55–0.65), LANN (OR = 0.80, 95% CI 0.69–0.94), and PVRT (OR = 0.80, 95% CI 0.71–0.96) (Supplementary Table S5). Linear regressions across 1-Mb windows also identified strong associations between recombination and one or both parental-topology frequencies at every reticulation (Fig. 2; Supplementary Table S4).

Associations with other predictors were less consistent. In 1-Mb regressions, GC content was strongly associated with at least one parental-topology frequency at five reticulations, with LANN the exception. Strong associations with repeat density and substitution rate were restricted to POBS. In the 10-kb MLR models, GC content and repeat density were associated with the odds of the major-parent topology relative to the minor-parent topology at LPOL, PGUT, and POBS. Other supported predictors were chromosome type at LPOL and PGUT, gene density at PGUT and POBS, chromosome size at PGUT, and substitution rate at POBS (Supplementary Tables S4–S5).

## Discussion

### Recombination and Mosaic Phylogenetic Structure

Recombination predicted the genomic distribution of local phylogenetic histories across Lampropeltini, but the direction of these associations varied among evolutionary events. Branch-specific concordance was strongly associated with recombination at 41% of branches and recombination was associated with relative support for alternative parental topologies at all six inferred reticulations (Figs. 1–3). Comparable studies have linked recombination to phylogenetic discordance or introgression in cats, rattlesnakes, *Heliconius* butterflies, *Xiphophorus* swordtails, and tinamous (Schumer et al. 2018; Edelman et al. 2019; Li et al. 2019; Martin et al. 2019; Aguillon et al. 2025; Bernstein et al. 2025; Santos et al. 2025; Musher et al. 2026). Our results extend these comparisons across multiple divergence and reticulation events within a single radiation.

The inferred *P. obsoletus* recombination map showed several expected genomic associations: recombination was lower on larger chromosomes and on the Z chromosome and positively associated with GC content. Relationships with gene density, repeat density, and substitution rate were weak. Chromosome architecture, crossover requirements, and recombination-associated GC-biased gene conversion offer mechanisms consistent with these patterns (Hunter 2015; Srikulnath et al. 2021; Clessin et al. 2025; Zedek et al. 2026).

The consistent association of recombination with parental-topology support is compatible with its influence on both lineage sorting and the retention of introduced ancestry through interactions with selection (Pease and Hahn 2013; Schumer et al. 2018). The variable associations with chromosome size and type, GC content, gene density, repeat density, and substitution rate suggest that these features are not interchangeable predictors of local history across reticulations. Gene density, for example, may reflect the distribution of targets of selection, whereas recombination influences how tightly neighboring ancestry remains linked to those targets (Schumer et al. 2018). Their different associations among events may therefore reflect differences in the distribution and effects of selected loci, although our analyses do not distinguish those mechanisms.

Higher recombination favored the major-parent topology relative to the minor-parent topology at LMRW, LPOL, and PGUT, with the reverse pattern at LANN, POBS, and PVRT. Although ILS and estimation error could also produce the alternative parental topologies, this variation is consistent with theoretical expectations that recombination-introgression relationships depend on selection and development of reproductive barriers during divergence. Positive relationships in *Heliconius* and *Xiphophorus* are consistent with stronger purging of introduced ancestry in regions of low recombination, where neutral alleles remain linked to incompatibilities (Schumer et al. 2018; Edelman et al. 2019; Martin et al. 2019; Aguillon et al. 2025). Selection favoring introduced alleles can instead retain more linked ancestry in regions of low recombination (Duranton and Pool 2022). In rattlesnakes, Farleigh et al. (2026) reported a shift from negative to positive recombination-introgression relationships with increasing divergence, consistent with a transition toward coupled polygenic barriers. Our analyses are compatible with such context dependence, but do not directly test the accumulation or coupling of barrier loci.

The PIS comparisons suggest that limited information may contribute unevenly to discordance across the phylogeny. However, the absence of a general decrease in discordance with increasing PIS does not exclude systematic estimation error. Unmodeled rate or compositional heterogeneity can introduce systematic phylogenetic estimation error, while a finite sample of locus histories can produce unequal discordant frequencies even under the ILS-only MSC. QD alone therefore does not establish a statistically significant departure from the ILS-only MSC or uniquely identify introgression (Pease et al. 2018). These ambiguities suggest that simulations incorporating the observed variation in information content and sequence evolution would help assess how much of the conflict requires a biological explanation beyond ILS.

Species-tree concordance decreased with recombination at most branches showing strong associations, as expected if higher recombination preserves more ILS or introgressed histories (Pease and Hahn 2013; Moran et al. 2021; Burbrink et al. 2025). The opposite relationship at seven branches and the contrasting parental-topology associations indicate that low-recombination regions do not universally favor the same history. Recombination is therefore informative about where phylogenetic histories vary, while identifying the responsible processes requires additional demographic and ancestry-based analyses.

### Historical Hybridization in Lampropeltini

Our results supporting six reticulations in Lampropeltini add to evidence that historical non-sister hybridization has been important in shaping genomic ancestry of many lineages (Taylor and Larson 2019; Schumer and Rieseberg 2026). In snakes, phylogenomic analyses support historical introgression within rattlesnakes and Malagasy Gem Snakes (Pseudoxyrhophiidae) (DeBaun et al. 2023; Myers et al. 2024). Previous phylogenomic and population genomic studies in Lampropeltini have supported historical lineage reticulation in *Lampropeltis*, and contemporary or ancestral gene flow in the genera *Arizona*, *Lampropeltis*, and *Pantherophis* (McKelvy and Burbrink 2017; Burbrink and Gehara 2018; Myers et al. 2020; Burbrink et al. 2021; Harrington and Burbrink 2023; Burbrink et al. 2024; Wood et al. 2025).

The three *Lampropeltis* reticulations inferred here (Figs. 2–3) extend earlier evidence of hybridization in this genus. Using anchored hybrid enrichment loci, Burbrink and Gehara (2018) inferred a reticulation event ancestral to the clade containing *L. mexicana*, *L. ruthveni*, and *L. webbi*. Their coalescent simulations and neural-network classification also supported historical hybridization in that lineage, and their ancestral-range reconstructions placed both parental lineages in northwestern Mexico and the southwestern United States, supporting opportunities for historical contact. Our study differs from theirs, however, in the composition of the inferred parental groups. Our LMRW major-parent topology places the *L. mexicana*–*L. ruthveni*–*L. webbi* clade sister to mountain kingsnakes excluding *L. alterna*, whereas their single-reticulation network included *L. alterna* in that sister group. Their minor-parent topology placed this clade sister to *L. polyzona* alone, whereas ours places it sister to the sampled Neotropical milksnakes (*L. abnorma*, *L. micropholis*, and *L. polyzona*). Both studies therefore support mixed ancestry from mountain kingsnake and Neotropical milksnake lineages in the ancestor of *L. mexicana*, *L. ruthveni*, and *L. webbi*.

The LANN reticulation inferred here (Figs. 2–3) extends earlier evidence of hybridization involving *L. annulata*, although the identity of the other parental lineage remains uncertain. Ruane et al. (2014) inferred historical mitochondrial introgression between *L. alterna* and both *L. annulata* and *L. gentilis*, while their MIGRATE-n analyses of 11 nuclear loci estimated low levels of gene flow between these species. Chambers et al. (2023) also identified a putative recent hybrid between *L. alterna* and *L. gentilis* in western Texas, treating the latter as *L. triangulum*. Burbrink and Gehara (2018) showed that some of their networks (h6 and h9) contained reticulations with *L. annulata* as the sole sampled descendant lineage (their Supplementary Fig. S3). Our major-parent topology places *L. annulata* sister to *L. gentilis*, consistent with their close affinity in earlier studies (Ruane et al. 2014; Chen et al. 2017; Burbrink et al. 2022). If this topology reflects divergence, LANN is consistent with subsequent introgression between ancestral *L. annulata* and a lineage related to the broad clade recovered in the minor-parent topology, comprising Neotropical milksnakes, *L. alterna*, the *L. mexicana*–*L. ruthveni*–*L. webbi* clade, and mountain kingsnakes. Alternatively, the minor-parent relationship may reflect divergence, followed by gene flow with a *L. gentilis*-related lineage, or multiple episodes of hybridization may have contributed to the mixed ancestry. The proximity of *L. annulata* and *L. alterna* populations near the transition between Tamaulipan thornscrub and Chihuahuan Desert habitats provides a plausible regional setting for historical contact (Ruane et al. 2014; Hansen and Salmon 2017; Myers et al. 2019a).

The LPOL reticulation provides a possible explanation for conflicting nuclear phylogenetic relationships among *L. polyzona*, *L. abnorma*, and *L. micropholis*. Previous analyses recovered *L. polyzona* sister to *L. abnorma* + *L. micropholis* (Ruane et al. 2014; Burbrink and Gehara 2018) or to *L. abnorma* alone (Chambers and Hillis 2020). The relative contributions of hybridization, ILS, and phylogenetic error to this discordance have remained unclear. Burbrink and Gehara (2018) showed some networks (h7, h8, and h10) with reticulations involving *L. polyzona* as the sole sampled descendant lineage (their Supplementary Fig. S3). Our inferred LPOL reticulation provides additional genome-wide support for ancestral hybridization and infers both previously reported relationships in its major- and minor-parent topologies, respectively. If the major-parent topology reflects divergence, LPOL is consistent with introgression between ancestral *L. polyzona* and an *L. abnorma*-related lineage. Alternatively, the minor-parent relationship may reflect divergence, with subsequent exchange involving a lineage related to the ancestor of *L. abnorma* and *L. micropholis*. The inferred ranges of *L. polyzona* and *L. abnorma* approach one another in southern Mexico, suggesting opportunities for historical contact (Ruane et al. 2014, 2015).

The PGUT reticulation offers a possible historical explanation for mitonuclear discordance in the cornsnake complex. Previous nuclear analyses placed *Pantherophis guttatus* sister to *P. slowinskii* + *P. emoryi*, whereas mitochondrial analyses placed it sister to *P. slowinskii* (Burbrink 2002; Myers et al. 2020; Marshall et al. 2021). Our network analysis recovers both previously reported relationships from nuclear data while accounting for ILS. Myers et al. (2020) favored initial divergence across the Mississippi River without ancestral gene flow, based on four-population models that also allowed recent migration between adjacent populations. The timing and direction of the inferred exchange, and its relationship to the mitonuclear discordance, remain unresolved.

The POBS reticulation suggests historical hybridization between the *Pantherophis obsoletus* lineage and a foxsnake-related lineage. Earlier mitochondrial and nuclear phylogenetic estimates supported a sister relationship between *P. obsoletus* and *P. bairdi*, which was also recovered by demographic model selection allowing migration among geographically adjacent ratsnake lineages (Burbrink et al. 2000, 2021). Those analyses addressed relationships and exchange within the ratsnake complex rather than the foxsnake connection inferred here. Our major-parent topology recovers the *P. obsoletus*–*P. bairdi* relationship, whereas the minor-parent topology places *P. obsoletus* sister to *P. vulpinus*. If the major-parent topology reflects divergence, the alternative affinity is consistent with subsequent introgression involving ancestral *P. obsoletus* and a foxsnake-related lineage. The unsampled western foxsnake, *P. ramspotti*, is sister to *P. vulpinus* and occurs west of the Mississippi River (Crother et al. 2011), as does *P. obsoletus* (Burbrink et al. 2021). This geographic setting makes exchange involving *P. ramspotti* or an ancestor of the two foxsnakes a plausible explanation. Sampling both foxsnake species and geographically representative *P. obsoletus* populations would help determine whether the inferred connection involves a particular foxsnake lineage or predates their divergence.

The PVRT reticulation supports historical hybridization as an explanation for the alternative affinities of *Pituophis vertebralis* to western *P. catenifer* and *P. lineaticollis*. Earlier mitochondrial analyses placed *P. vertebralis* within the *P. catenifer* complex rather than with the mainland species *P. deppei* or *P. lineaticollis* (Rodríguez-Robles and De Jesús-Escobar 2000). A relationship with one of these mainland lineages was predicted by the trans-Gulf vicariance hypothesis, under which rifting separated Cape-region populations from relatives on mainland Mexico. Our major-parent topology places *P. vertebralis* with western *P. catenifer*, whereas the minor-parent topology recovers the predicted mainland affinity with *P. lineaticollis*. A reticulate history could therefore reconcile the mainland connection with the mitochondrial *P. catenifer* relationship. *Pituophis vertebralis* occurs near western *P. catenifer* on the Baja California Peninsula but far from *P. lineaticollis* in southern Mexico and Guatemala (Grismer 1997; Rodríguez-Robles and De Jesús-Escobar 2000). Hybrid speciation involving both parental groups, or later introgression from a *P. lineaticollis*-related lineage, would require historical contact beyond that suggested by their present distributions. Alternatively, divergence from a mainland ancestor related to *P. lineaticollis*, followed by exchange with western *P. catenifer* on the peninsula, provides a geographically plausible sequence. Relevant *Pituophis* divergences in our timetree occurred during the late Miocene (Fig. 1), broadly overlapping development of the Gulf of California approximately 8–6 Ma (Umhoefer et al. 2018). This temporal overlap is compatible with a trans-Gulf vicariance scenario, although the timetree does not directly date the hypothesized mainland divergence or the reticulation. Broader sampling across the peninsula and mainland Mexico, together with dated network analyses, could test whether mainland divergence preceded exchange with western *P. catenifer*.

## Future Directions

Resolving the histories underlying the six inferred reticulations will require determining which lineages exchanged genes and estimating when and in which direction that exchange occurred. Denser geographic sampling across species ranges could help identify contemporary contact zones and, together with historical demographic analyses, distinguish exchange involving sampled species from exchange involving their ancestors or unsampled relatives. Joint analyses of topology frequencies and coalescence-time distributions could help distinguish relationships reflecting species divergence from those reflecting introgression, without assuming that the major-parent topology represents the divergence history (Hibbins and Hahn 2019, 2024). Testing hybrid speciation would additionally require evidence that hybridization contributed to reproductive isolation, because mixed ancestry alone does not establish this process (Schumer et al. 2014).

The contrasting recombination associations raise questions about how introgression, lineage sorting, and selection shape local phylogenetic histories. Population-level ancestry analyses that account for ILS could test whether differences in support for alternative parental topologies reflect differences in the amount of introgressed ancestry retained across the genome. Comparing observed ancestry patterns with simulations incorporating alternative demographic histories and selection favoring or opposing introgression could help evaluate explanations for the contrasting recombination associations (Schumer et al. 2018; Duranton and Pool 2022). Recombination maps from additional Lampropeltini lineages could test whether the strength and direction of these associations persist when recombination is estimated in the lineages involved in each reticulation. Generating de novo, haplotype-resolved long-read genome assemblies across Lampropeltini would enable tests of how structural variation is associated with recombination and local phylogenetic histories.

## Conclusions

Whole-genome analyses spanning all nine Lampropeltini genera recovered identical species-tree topologies from genomic windows and protein-coding gene regions despite pervasive discordance among local genealogies. Network analyses supported six historical reticulations across *Lampropeltis*, *Pantherophis*, and *Pituophis*, extending evidence that hybridization contributed to the evolutionary history of this radiation. Recombination predicted species-tree concordance and was the most consistent genomic predictor of relative support for alternative parental topologies across reticulations, whereas associations with other genomic features varied among events. The direction of recombination associations also differed among divergence and reticulation events, consistent with differences in lineage sorting and the history of introduced ancestry. These results highlight the value of incorporating recombination and genomic context when interpreting phylogenomic discordance.

## Acknowledgments

We thank the New Mexico Department of Game and Fish, Arizona Game and Fish Department, Texas Parks and Wildlife Department, U.S. Fish and Wildlife Service, and Secretariat of Environment and Natural Resources of Mexico for facilitating collection of genetic samples. For tissue loans, we thank Ana Motta and Rafe Brown (University of Kansas Biodiversity Institute); Carol Spencer and Natalie Ng (Museum of Vertebrate Zoology); Dave Blackburn, Terry Lott, Coleman Sheehy III, and Pamela Soltis (University of Florida Genetic Resources Repository and Florida Museum of Natural History); Travis Taggart (Fort Hays State University Sternberg Museum of Natural History); Lauren Vonnahme, David Dickey, Svetlana Katanova, and Elizabeth Viebranz (American Museum of Natural History); and Sara Ruane and Joshua Mata (Field Museum of Natural History). We thank Kyle Elmore for the photograph of *A. elegans* (Fig. 1e).

## Author Contributions

JLW and FTB conceived the study, and JLW wrote the first draft. JLW and DD conducted analyses. All authors contributed to the conceptual development of the study and edited the manuscript.

## Data Availability

All original data and scripts necessary to reproduce the analyses reported in this study will be available through Dryad (https://doi.org/10.5061/dryad.vt4b8gv8x) upon publication. Raw sequencing data are associated with NCBI BioProject PRJNA1398984.

