## Supplementary Tables for "Hybridization and Recombination Shape a Mosaic Phylogenetic History in New World Ratsnakes (Serpentes: Colubridae: Lampropeltini)"



| | | | *Page* |
|---|---|---|---|
| **Table S1** | – | Samples, localities, geographic coordinates, and sequence accessions for the 61 samples in the study. | 2–3 |
| **Table S2** | – | Fossil calibrations and node-age priors for divergence-time estimation. | 4 |
| **Table S3** | – | Associations of recombination rate with genomic variables and phylogenomic discordance across windows and chromosomes. | 5 |
| **Table S4** | – | Associations between local topology frequencies and genomic variables in 1-Mb intervals for the six reticulations. | 6–8 |
| **Table S5** | – | Multinomial logistic regressions of 10-kb window topologies on genomic predictors. | 9 |
| **Table S6** | – | Definitions, units, and genomic scales of the variables used in the regression analyses. | 10 |
| **Table S7** | – | BUSCO completeness of the 53 newly assembled genomes. | 11 |
| **Table S8** | – | Repeat composition of the 53 newly assembled genomes. | 12 |
| **Table S9** | – | Recombination rate on the Z chromosome relative to autosomes in 10-kb windows. | 13 |
| **Table S10** | – | Linear regressions involving assembly completeness, gene concordance, quartet differential, and tree discordance. | 14 |
| **Table S11** | – | Branch-specific regressions of 1-Mb gene concordance factor (gCF) on mean parsimony-informative site count. | 15 |
| **Table S12** | – | Branch-specific regressions of 1-Mb gCF on mean recombination rate. | 16 |



---

**Bold type.** In Tables S3, S4, and S10–S12, bold rows identify strong associations. All have adjusted $R^2 \geq 0.10$ and $P < 0.01$, based on unrounded values. In Table S9, bold type highlights the chromosome contrast whose 95% confidence interval for the odds ratio excludes 1.

### Table S1. Samples and sequence-data accessions.

| Taxon | Sample ID | New sequence data[a] | Data use | Locality[b] | Latitude, longitude (°) | BioSample | SRA run[c] |
| --- | --- | --- | --- | --- | --- | --- | --- |
| *Arizona elegans* | AMNH R-177707 | yes | Phylogenomic | NM 1, Socorro County, New Mexico, USA | 33.813, −106.888 | SAMN54472401 | SRR38750197 |
| *Arizona occidentalis* | HBS 135684 | no | Phylogenomic | Fairbanks Ranch, San Diego County, California, USA | 33.001, −117.204 | SAMN24818160 | SRR18360829 |
| *Bogertophis rosaliae* | MVZ:Herp:218025 | yes | Phylogenomic | Isla San Marcos, Gulf of California Islands, Baja California Sur, Mexico | 27.217, −112.067 | SAMN54472402 | SRR38739982 |
| *Bogertophis subocularis* | EAM 200 | yes | Phylogenomic | Eddy County, New Mexico, USA | 32.428, −104.543 | SAMN60263114 | SRR38752724<br>SRR39228959 |
| *Cemophora coccinea* | KU 289521 | yes | Phylogenomic | East Side Rd. off of Old Omen Rd., Smith County, Texas, USA | 32.244, −95.160 | SAMN60263115 | SRR38842931 |
| *Coronella girondica* | MVZ:Herp:232085 | yes | Phylogenomic | 10.3 km N Facinas, Cadiz, Andalusia, Spain | Not collected | SAMN60263116 | SRR38842930 |
| *Elaphe carinata* | CAS 214894 | yes | Phylogenomic | along road from Gongshan, north along Salween River, Nu Jiang Prefecture, Yunnan Province, China | 27.818, 98.693 | SAMN60263117 | SRR38842929 |
| *Elaphe climacophora* | LSUMZ:herpsTissues:8560 | yes | Phylogenomic | Japan | Not collected | SAMN60263118 | SRR42074819 |
| *Elaphe dione* | CAS 238816 | yes | Phylogenomic | 18.5 km SE (by air) of Bayan Nuur (Bayan-Olgiy), 0.4 km E (by air) of Khovd Gol, Uvs Province, Mongolia | 48.822, 91.326 | SAMN60263119 | SRR38842927 |
| *Euprepiophis mandarinus* | CAS 224384 | yes | Phylogenomic | Putao District, Myanmar | 28.017, 97.600 | SAMN60263120 | SRR38842926 |
| *Lampropeltis abnorma* | AMNH R-502309 | yes | Phylogenomic | Southern Honduras, Choluteca, Honduras | 13.385, −87.082 | SAMN60263121 | SRR42075359 |
| *Lampropeltis alterna* | AMNH R-500661 | yes | Phylogenomic | Sierra Los Pichacos, Nuevo Leon, Mexico | 26.251, −100.697 | SAMN60263122 | SRR42080023 |
| *Lampropeltis annulata* | RH 11 | yes | Phylogenomic | Queretaro, Mexico | 21.21, −99.47 | SAMN60263123 | SRR38842932 |
| *Lampropeltis californiae* | CAS 263140 | yes | Phylogenomic | Highway 88, 0.1 km W (by road) of intersection with Wicklow Way, Amador County, California, USA | 38.361, −120.808 | SAMN65845724 | Pending |
| *Lampropeltis calligaster* | KU 332065 | yes | Phylogenomic | Railroad tracks between 105th and College Boulevard, Johnson County, Kansas, USA | 38.938, −94.808 | SAMN60264471 | SRR38843389 |
| *Lampropeltis elapsoides* | NCSM 74542 | yes | Phylogenomic | Chesterfield County, South Carolina, USA | — | SAMN60263124 | SRR38843388 |
| *Lampropeltis extenuata* | FLMNH 179290 | yes | Phylogenomic | Gilchrist County, Florida, USA | Suppressed | SAMN60263125 | SRR38843387 |
| *Lampropeltis gentilis* | AMNH R-179189 | yes | Phylogenomic | Hodgeman County, Kansas, USA | — | SAMN60263126 | SRR39228958 |
| *Lampropeltis getula* | FLMNH 173210 | yes | Phylogenomic | County Road 361, 0.68 mi S SW 871 Street, Dixie County, Florida, USA | 29.524, −83.374 | SAMN60263127 | Pending |
| *Lampropeltis holbrooki* | FHSM 15645 | yes | Phylogenomic | Jct. Colonial Parkway & Westside Way, Harris County, Texas, USA | 29.793, −95.768 | SAMN60263128 | Pending |
| *Lampropeltis knoblochi* | AMNH R-500789 | yes | Phylogenomic | Animas Mountains, Hidalgo County, New Mexico, USA | 31.6, −108.775 | SAMN60263129 | SRR38843386 |
| *Lampropeltis mexicana* | AMNH R-500763 | yes | Phylogenomic | W Durango, Durango, Mexico | 24.020, −104.734 | SAMN60263130 | SRR42080024 |
| *Lampropeltis micropholis* | USNM 578513 | yes | Phylogenomic | El Copé, Coclé, Panama | 8.619, −80.579 | SAMN60263131 | SRR38843385 |
| *Lampropeltis multifasciata* | MVZ:Herp:229883 | yes | Phylogenomic | Bottcher's Gap, Monterey County, California, USA | 36.353, −121.807 | SAMN65846174 | SRR42242082 |
| *Lampropeltis nigra* | FHSM 9864 | yes | Phylogenomic | Natual Bridge State Resort Park, Dourson Farm, Powell County, Kentucky, USA | — | SAMN60263132 | Pending |
| *Lampropeltis occipitolineata* | AMNH R-500667 | yes | Phylogenomic | Lake Okeechobee, Okeechobee County, Florida, USA | 27.240, −80.830 | SAMN60263133 | SRR38890214 |
| *Lampropeltis polyzona* | AMNH R-502891 | yes | Phylogenomic | Zapotitlan Salinas, Puebla, Mexico | — | SAMN60263134 | SRR38843051 |
| *Lampropeltis pyromelana* | AMNH R-500794 | yes | Phylogenomic | Oak Creek, Coconino County, Arizona, USA | 35.954, −111.754 | SAMN60263135 | SRR42082053 |
| *Lampropeltis rhombomaculata* | MVZ:Herp:175969 | yes | Phylogenomic | 2.5 mi SSE (by air) Raleigh off County Rd. 2530, Wake County, North Carolina, USA | 35.787, −78.625 | SAMN60263136 | SRR38890922 |
| *Lampropeltis ruthveni* | AMNH R-500807 | yes | Phylogenomic | Tapalpa, Jalisco, Mexico | — | SAMN60263137 | SRR38891092 |

[a] Of 61 samples, 57 contributed to phylogenomics, three only to the recombination map, and one served as the reference. “Both” marks the fourth map sample, also used for phylogenomics.

[b] Localities list site, county or district, state or province, and country when known. Coordinates use up to three decimal places. A dash indicates missing data. Sensitive coordinates are withheld.

[c] “Pending” indicates an unassigned Sequence Read Archive (SRA) run accession. Full sample metadata are in the Analysis Scripts and Source Data archive.

### Table S1. Samples and sequence-data accessions. *(continued)*

| Taxon | Sample ID | New sequence data[a] | Data use | Locality[b] | Latitude, longitude (°) | BioSample | SRA run[c] |
| --- | --- | --- | --- | --- | --- | --- | --- |
| *Lampropeltis splendida* | AMNH R-500739 | yes | Phylogenomic | SR 185 at Radium Springs, Doña Ana County, New Mexico, USA | 32.498, −106.939 | SAMN60263138 | Pending |
| *Lampropeltis triangulum* | SR 1453 | yes | Phylogenomic | Jo Davies County, Illinois, USA | 42.401, −90.437 | SAMN60263139 | SRR39447651 |
| *Lampropeltis webbi* | AMNH R-500849 | yes | Phylogenomic | 16.7 mi E of El Palmito, Durango, Mexico | 23.654, −105.782 | SAMN60263140 | SRR38890213 |
| *Lampropeltis zonata* | AMNH R-500851 | yes | Phylogenomic | Big Basin State Park, Waddell Creek, Santa Cruz, California, USA | 37.100, −122.279 | SAMN60263141 | SRR38890212 |
| *Oocatochus rufodorsatus* | LSUMZ H-6812 | yes | Phylogenomic | South Korea | Not collected | SAMN60263378 | SRR38890921 |
| *Pantherophis alleghaniensis* | AMNH R-177539 | yes | Phylogenomic | Santa Rosa County, Florida, USA | 30.745, −86.945 | SAMN60263379 | Pending |
| *Pantherophis alleghaniensis* × *P. obsoletus* (hybrid) | AMNH R-178746 | no | Reference | Joyce Wildlife Management Area, approximately 200 yards south of board walk entrance, Tangipahoa Parish, Louisiana, USA | 30.394, −90.428 | SAMN32908215 | — |
| *Pantherophis bairdi* | AMNH R-177733 | yes | Phylogenomic | Jeff Davis County, Texas, USA | 30.807, −103.884 | SAMN60263380 | Pending |
| *Pantherophis emoryi* | KU 276489 | yes | Phylogenomic | Sun City Road (Night Cruising), Barber County, Kansas, USA | — | SAMN60263381 | SRR38892010 |
| *Pantherophis guttatus* | PanGut1 | no | Phylogenomic | — | — | SAMN25637154 | — |
| *Pantherophis obsoletus* | AMNH R-501363 | yes | Both | Grimes County, Texas, USA | 30.568, −95.853 | SAMN60263382 | Pending |
| *Pantherophis obsoletus* | KU 337080 | yes | Map | Shermerhorn park/Shoal Creek, Cherokee County, Kansas, United States | 37.043, −94.643 | SAMN65847655 | Pending |
| *Pantherophis obsoletus* | DBS 336 | yes | Map | 6 mi W of Byars on Hwy 59, McClain County, Oklahoma, United States | 34.884, −97.157 | SAMN65847730 | Pending |
| *Pantherophis obsoletus* | LSUMZ H3388 | yes | Map | T13S, R5E, Sec. 29, Geary County, Kansas, United States | 38.999, −96.792 | SAMN16824045 | Pending |
| *Pantherophis quadrivittatus* | AMNH R-501162 | yes | Phylogenomic | Langdale Road, cane fields, Glades County, Florida, USA | 26.826, −81.070 | SAMN60263383 | Pending |
| *Pantherophis slowinskii* | LSUMZ 99213 | yes | Phylogenomic | E end of Bettye Loop, 3.5 miles (5.6k) N, 1.33 miles (2.2k) E of the Longville Intersection, Beauregard Parish, Louisiana, USA | 30.656, −93.21 | SAMN60263384 | SRR38889576 |
| *Pantherophis vulpinus* | SR 1274 | yes | Phylogenomic | Will County, Illinois, USA | 41.390, −88.237 | SAMN60263385 | SRR39229143 |
| *Pituophis catenifer annectens* | HBS 135680 | no | Phylogenomic | Los Angeles, California, USA | 33.055, −117.279 | SAMN33386007 | — |
| *Pituophis catenifer pumilus* | PC 167 | no | Phylogenomic | Santa Cruz Island, California, USA | — | SAMN14089663 | — |
| *Pituophis catenifer sayi* | AMNH R-502452 | yes | Phylogenomic | Presidio County, Texas, USA | 29.821, −104.306 | SAMN60263386 | SRR38890991 |
| *Pituophis deppei* | MVZ:Herp:164796 | yes | Phylogenomic | San Martín de las Pirámides, Mexico | — | SAMN60263387 | SRR38890990 |
| *Pituophis lineaticollis* | MVZ:Herp:164795 | yes | Phylogenomic | Oaxaca, Mexico | — | SAMN60263388 | SRR38890989 |
| *Pituophis melanoleucus* | AMNH R-177030 | yes | Phylogenomic | Franklin County, Florida, USA | 30.000, −84.878 | SAMN60263389 | SRR38890988 |
| *Pituophis ruthveni* | FLMNH 164295 | yes | Phylogenomic | N/A (Zoo Miami) | — | SAMN60263390 | SRR38891665 |
| *Pituophis vertebralis* | EAM 858 | yes | Phylogenomic | Durango, Mexico | — | SAMN60263391 | SRR39447653 |
| *Pseudelaphe flavirufa* | LSUMZ H-7975 | yes | Phylogenomic | Quintana Roo, Mexico | Not collected | SAMN60263392 | SRR39447652 |
| *Rhinocheilus lecontei* (Eastern) | AMNH R-177748 | yes | Phylogenomic | Reeves County, Texas, USA | 31.202, −103.743 | SAMN60263393 | SRR39228957 |
| *Rhinocheilus lecontei* (Western) | AMNH R-502405 | yes | Phylogenomic | S. Ruby Rd., Pima County, Arizona, USA | 31.544, −111.305 | SAMN60263394 | SRR38890920 |
| *Senticolis triaspis intermedia* | EAM 347 | yes | Phylogenomic | West Portal Rd, Cochise County, Arizona, USA | 31.914, −109.123 | SAMN60263395 | SRR39229115 |
| *Senticolis triaspis triaspis* | MVZ:Herp:207362 | yes | Phylogenomic | trail from Finca Harold to Casa Mengo, Volcan Cacao, Guanacaste, Costa Rica | 10.933, −85.45 | SAMN60263396 | SRR38890923 |
| *Zamenis longissimus* | CAS 173169 | yes | Phylogenomic | [former] Yugoslavia | Not collected | SAMN60263397 | SRR39229119 |

[a] Of 61 samples, 57 contributed to phylogenomics, three only to the recombination map, and one served as the reference. “Both” marks the fourth map sample, also used for phylogenomics.

[b] Localities list site, county or district, state or province, and country when known. Coordinates use up to three decimal places. A dash indicates missing data. Sensitive coordinates are withheld.

[c] “Pending” indicates an unassigned Sequence Read Archive (SRA) run accession. Full sample metadata are in the Analysis Scripts and Source Data archive.

### Table S2. Fossil calibrations used for divergence-time estimation.

| Calibrated node[a] | RelTime age distribution | Arithmetic mean and central 95% interval (Ma) | Fossil taxon | Fossil age range (Ma)[b] | Node-age prior (Ma) |
| --- | --- | --- | --- | --- | --- |
| MRCA (*Lampropeltis*, *Senticolis*) | lognormal(offset = 11.4, mean = 1, stdev = 0.66) | 14.78; 12.15–21.31 | *Pseudocemophora* cf. *antiqua* | 16.3–20.6 | 20.6; 11.4–37.1 |
| MRCA (*Pantherophis*, *Pituophis*) | lognormal(offset = 9.5, mean = 1, stdev = 0.66) | 12.88; 10.25–19.41 | *Elaphe (Pantherophis) kansensis* | 5.3–16.3 | 15.5; 9.5–25.3 |
| MRCA (*Cemophora*, *Lampropeltis*) | lognormal(offset = 8.4, mean = 1, stdev = 0.66) | 11.78; 9.15–18.31 | *Lampropeltis similis* | 5.3–14.5 | 13.75; 8.4–24.4 |

[a] MRCA denotes the most recent common ancestor. Ages and offsets are in millions of years ago (Ma). Lognormal parameters follow the RelTime calibration specification.

[b] Pyron and Burbrink (2012) summarized the fossil ages from Holman (2000). The node-age priors follow Pyron and Burbrink (2009), based on Holman (2000).

Holman J.A. 2000. Fossil snakes of North America: origin, evolution, distribution, paleoecology. Bloomington (IN): Indiana University Press. 357 p.

Pyron R.A., Burbrink F.T. 2009. Neogene diversification and taxonomic stability in the snake tribe Lampropeltini (Serpentes: Colubridae). Mol. Phylogenet. Evol. 52:524–529. https://doi.org/10.1016/j.ympev.2009.02.008

Pyron R.A., Burbrink F.T. 2012. Trait-dependent diversification and the impact of palaeontological data on evolutionary hypothesis testing in New World ratsnakes (tribe Lampropeltini). Journal of Evolutionary Biology. 25:497–508. https://doi.org/10.1111/j.1420-9101.2011.02440.x

### Table S3. Associations of recombination rate with genomic variables and phylogenomic discordance.

| Variable 1[a] | Variable 2 | Pearson $r$ | Adjusted $R^2$ | $P$ | $N$ | Slope | 99% CI[b] |
| --- | --- | --- | --- | --- | --- | --- | --- |
| 10-kb recombination rate | 10-kb window gene count | 0.036 | 0.001 | <0.001 | 152,418 | $2.60 \times 10^{-11}$ | $[-8.34 \times 10^{-12}, 6.04 \times 10^{-11}]$ |
| 10-kb recombination rate | Size of chromosome containing the 10-kb window | −0.205 | 0.042 | <0.001 | 150,420 | $-1.88 \times 10^{-18}$ | $[-3.80 \times 10^{-18}, 3.42 \times 10^{-20}]$ |
| **Chromosome-wide mean recombination rate** | **chromosome size** | **−0.638** | **0.370** | **0.004** | **18** | $\mathbf{-2.20 \times 10^{-18}}$ | — |
| 10-kb recombination rate | 10-kb window GC content | 0.278 | 0.077 | <0.001 | 150,420 | $2.86 \times 10^{-9}$ | $[1.77 \times 10^{-9}, 3.96 \times 10^{-9}]$ |
| 10-kb recombination rate | 10-kb window nRF | 0.050 | 0.002 | <0.001 | 111,617 | $1.28 \times 10^{7}$ | $[-4.57 \times 10^{5}, 2.61 \times 10^{7}]$ |
| 10-kb recombination rate | 10-kb window repeat sequence density | −0.029 | $8.32 \times 10^{-4}$ | <0.001 | 152,418 | $-6.27 \times 10^{-15}$ | $[-3.00 \times 10^{-14}, 1.75 \times 10^{-14}]$ |
| 10-kb recombination rate | 10-kb window substitution rate | 0.036 | 0.001 | <0.001 | 149,360 | $6.29 \times 10^{-9}$ | $[-2.07 \times 10^{-9}, 1.47 \times 10^{-8}]$ |
| 1-Mb mean recombination rate | 1-Mb mean nRF | 0.207 | 0.042 | <0.001 | 1,492 | $3.87 \times 10^{7}$ | $[3.52 \times 10^{6}, 7.40 \times 10^{7}]$ |

[a] Each linear model includes an intercept. Recombination rate is the response except in the two models of normalized Robinson–Foulds distance (nRF), where it is the predictor. $N$ counts paired observations. $P$ tests for a zero slope under ordinary least squares (two-sided, unadjusted).

[b] The pointwise 99% confidence intervals (CIs) for slopes use CR2 standard errors clustered by chromosome scaffold and Satterthwaite degrees of freedom. The chromosome-wide regression weights all 18 chromosomes equally. A dash indicates that no interval was reported.

The January 2026 ReLERNN map uses four *Pantherophis obsoletus* individuals mapped to PanAll1. Chromosome means include all finite rates, including zeros. Each 1-Mb interval requires a rate for every indexed 10-kb window.

PanAll1 annotations supply gene counts and repeat densities. Each gene counts once per overlapping 10-kb window. Chromosome sizes come from PanAll1 and *Thamnophis elegans*. GC content is the fraction of guanine and cytosine in each alignment.

For nRF, we divided the Robinson–Foulds distance between each complete, label-matched 57-taxon window tree and the ASTRAL window species tree by 108. The 10-kb regression uses 111,617 complete trees with finite rates, including zeros. Table S10 gives the regressions on parsimony-informative sites.

The 1-Mb means were calculated independently (Table S6). Of 1,494 intervals with a mean rate and 1,597 with mean nRF across all complete trees, 1,492 had both.

The window substitution rate equals the sum of window-tree branch lengths (substitutions per site) times alignment width (sites), divided by the sum of species timetree branch lengths (years).

Bold type indicates a strong association (adjusted $R^2 \geq 0.10$ and $P < 0.01$).

### Table S4. Associations between topology frequencies and genomic variables in 1-Mb windows.

| Reticulation[a] | Topology[b] | Genomic variable | Pearson $r$ | Adjusted $R^2$ | $P$[c] | $N$ | Slope | 99% CI[d] |
|---|---|---|---|---|---|---|---|---|
| PVRT | Major-parent | recombination rate | −0.052 | 0.002 | 0.046 | 1,494 | $-2.36×10^{7}$ | $[-1.60 × 10^{8}, 1.13 × 10^{8}]$ |
| PVRT | Major-parent | GC content | 0.103 | 0.010 | <0.001 | 1,599 | 0.408 | [−0.442, 1.258] |
| PVRT | Major-parent | gene density | 0.020 | $-2.39×10^{-4}$ | 0.432 | 1,599 | $2.36×10^{-4}$ | [−0.002, 0.002] |
| PVRT | Major-parent | repeat sequence density | −0.002 | $-6.20×10^{-4}$ | 0.923 | 1,599 | $-2.90×10^{-9}$ | $[-3.40 × 10^{-7}, 3.34 × 10^{-7}]$ |
| PVRT | Major-parent | substitution rate | −0.156 | 0.023 | <0.001 | 1,069 | −54.815 | [−132.004, 22.374] |
| PVRT | Major-parent | chromosome size | −0.224 | 0.050 | <0.001 | 1,599 | $-6.17×10^{-10}$ | $[-1.58 × 10^{-9}, 3.50 × 10^{-10}]$ |
| **PVRT** | **Major-parent** | **nRF** | **−0.509** | **0.259** | **<0.001** | **1,597** | **−1.173** | **[−1.702, −0.645]** |
| **PVRT** | **Minor-parent** | **recombination rate** | **0.472** | **0.223** | **<0.001** | **1,494** | **$6.45×10^{7}$** | **$[4.35 × 10^{7}, 8.56 × 10^{7}]$** |
| **PVRT** | **Minor-parent** | **GC content** | **0.337** | **0.113** | **<0.001** | **1,599** | **0.396** | **[0.230, 0.562]** |
| PVRT | Minor-parent | gene density | 0.123 | 0.015 | <0.001 | 1,599 | $4.40×10^{-4}$ | $[-3.84 × 10^{-5}, 9.19 × 10^{-4}]$ |
| PVRT | Minor-parent | repeat sequence density | 0.059 | 0.003 | 0.018 | 1,599 | $2.11×10^{-8}$ | $[-7.52 × 10^{-8}, 1.17 × 10^{-7}]$ |
| PVRT | Minor-parent | substitution rate | 0.312 | 0.096 | <0.001 | 1,069 | 33.250 | [6.956, 59.543] |
| PVRT | Minor-parent | chromosome size | −0.072 | 0.005 | 0.004 | 1,599 | $-5.90×10^{-11}$ | $[-2.55 × 10^{-10}, 1.37 × 10^{-10}]$ |
| **PVRT** | **Minor-parent** | **nRF** | **0.362** | **0.130** | **<0.001** | **1,597** | **0.248** | **[0.087, 0.409]** |
| PVRT | Other | recombination rate | −0.056 | 0.002 | 0.030 | 1,494 | $-2.49×10^{7}$ | $[-1.68 × 10^{8}, 1.18 × 10^{8}]$ |
| PVRT | Other | GC content | −0.233 | 0.054 | <0.001 | 1,599 | −0.891 | [−1.628, −0.154] |
| PVRT | Other | gene density | −0.044 | 0.001 | 0.077 | 1,599 | $-5.14×10^{-4}$ | [−0.002, 0.001] |
| PVRT | Other | repeat sequence density | −0.093 | 0.008 | <0.001 | 1,599 | $-1.08×10^{-7}$ | $[-4.97 × 10^{-7}, 2.81 × 10^{-7}]$ |
| PVRT | Other | substitution rate | 0.057 | 0.002 | 0.064 | 1,069 | 19.299 | [−70.212, 108.810] |
| PVRT | Other | chromosome size | 0.260 | 0.067 | <0.001 | 1,599 | $6.95×10^{-10}$ | $[-3.53 × 10^{-10}, 1.74 × 10^{-9}]$ |
| **PVRT** | **Other** | **nRF** | **0.361** | **0.130** | **<0.001** | **1,597** | **0.808** | **[0.342, 1.274]** |
| **PGUT** | **Major-parent** | **recombination rate** | **0.396** | **0.157** | **<0.001** | **1,494** | **$2.72×10^{8}$** | **$[7.72 × 10^{7}, 4.67 × 10^{8}]$** |
| **PGUT** | **Major-parent** | **GC content** | **0.324** | **0.104** | **<0.001** | **1,599** | **1.896** | **[0.923, 2.869]** |
| PGUT | Major-parent | gene density | 0.239 | 0.057 | <0.001 | 1,599 | 0.004 | [0.003, 0.006] |
| PGUT | Major-parent | repeat sequence density | −0.277 | 0.076 | <0.001 | 1,599 | $-4.92×10^{-7}$ | $[-9.43 × 10^{-7}, -4.07 × 10^{-8}]$ |
| PGUT | Major-parent | substitution rate | 0.148 | 0.021 | <0.001 | 1,069 | 78.687 | [−60.286, 217.659] |
| PGUT | Major-parent | chromosome size | −0.101 | 0.010 | <0.001 | 1,599 | $-4.15×10^{-10}$ | $[-1.92 × 10^{-9}, 1.09 × 10^{-9}]$ |
| PGUT | Major-parent | nRF | 0.020 | $-2.44×10^{-4}$ | 0.435 | 1,597 | 0.067 | [−0.560, 0.694] |
| **PGUT** | **Minor-parent** | **recombination rate** | **−0.496** | **0.245** | **<0.001** | **1,494** | **$-4.13×10^{8}$** | **$[-6.18 × 10^{8}, -2.09 × 10^{8}]$** |
| **PGUT** | **Minor-parent** | **GC content** | **−0.444** | **0.197** | **<0.001** | **1,599** | **−3.151** | **[−4.327, −1.974]** |
| PGUT | Minor-parent | gene density | −0.173 | 0.029 | <0.001 | 1,599 | −0.004 | [−0.005, −0.002] |
| PGUT | Minor-parent | repeat sequence density | −0.002 | $-6.22×10^{-4}$ | 0.938 | 1,599 | $-4.17×10^{-9}$ | $[-6.20 × 10^{-7}, 6.11 × 10^{-7}]$ |
| PGUT | Minor-parent | substitution rate | −0.276 | 0.076 | <0.001 | 1,069 | −185.425 | [−394.980, 24.129] |
| PGUT | Minor-parent | chromosome size | 0.104 | 0.010 | <0.001 | 1,599 | $5.15×10^{-10}$ | $[-1.17 × 10^{-9}, 2.20 × 10^{-9}]$ |
| **PGUT** | **Minor-parent** | **nRF** | **−0.359** | **0.128** | **<0.001** | **1,597** | **−1.488** | **[−2.186, −0.790]** |
| **PGUT** | **Other** | **recombination rate** | **0.392** | **0.153** | **<0.001** | **1,494** | **$1.57×10^{8}$** | **$[1.04 × 10^{8}, 2.11 × 10^{8}]$** |
| **PGUT** | **Other** | **GC content** | **0.324** | **0.105** | **<0.001** | **1,599** | **1.167** | **[0.405, 1.930]** |
| PGUT | Other | gene density | −0.033 | $4.90×10^{-4}$ | 0.182 | 1,599 | $-3.65×10^{-4}$ | $[-0.001, 6.80 × 10^{-4}]$ |
| **PGUT** | **Other** | **repeat sequence density** | **0.372** | **0.138** | **<0.001** | **1,599** | **$4.06×10^{-7}$** | **$[1.65 × 10^{-7}, 6.47 × 10^{-7}]$** |
| **PGUT** | **Other** | **substitution rate** | **0.365** | **0.133** | **<0.001** | **1,069** | **104.473** | **[19.298, 189.648]** |
| PGUT | Other | chromosome size | −0.033 | $4.32×10^{-4}$ | 0.194 | 1,599 | $-8.16×10^{-11}$ | $[-5.10 × 10^{-10}, 3.47 × 10^{-10}]$ |
| **PGUT** | **Other** | **nRF** | **0.619** | **0.383** | **<0.001** | **1,597** | **1.304** | **[0.980, 1.628]** |

[a] PVRT, *Pituophis vertebralis*. PGUT, *Pantherophis guttatus*. POBS, *Pantherophis obsoletus*. LMRW, *Lampropeltis mexicana* + *L. ruthveni* + *L. webbi*. LPOL, *L. polyzona*. LANN, *L. annulata*.

[b] Each topology frequency uses all indexed 10-kb records in its interval. Of 155,773 records per lineage, 954 were unclassified. Other topologies match neither parent. No minimum tree count was imposed.

[c] Each regression includes one predictor and an intercept. $P$ is the two-sided, unadjusted ordinary least squares test of a zero slope. The criterion for a strong association is adjusted $R^2 ≥ 0.10$ and $P < 0.01$. $N$ counts intervals.

[d] Pointwise 99% slope confidence intervals (CIs) use CR2 standard errors clustered by chromosome scaffold and Satterthwaite degrees of freedom.

Gene density counts each annotated PanAll1 protein-coding gene once per overlapping 1-Mb interval. All 18 gene-density models use 1,599 raw counts, including the Z chromosome and 18 shorter terminal intervals. See Table S6 for definitions.

### Table S4. Associations between topology frequencies and genomic variables in 1-Mb windows. *(continued)*

| Reticulation[a] | Topology[b] | Genomic variable | Pearson $r$ | Adjusted $R^2$ | $P$[c] | $N$ | Slope | 99% CI[d] |
|---|---|---|---|---|---|---|---|---|
| **POBS** | **Major-parent** | **recombination rate** | **−0.657** | **0.431** | **<0.001** | **1,494** | $\mathbf{-4.75\times10^{8}}$ | $\mathbf{[-5.85 \times 10^{8}, -3.66 \times 10^{8}]}$ |
| **POBS** | **Major-parent** | **GC content** | **−0.596** | **0.355** | **<0.001** | **1,599** | **−3.784** | **[−4.615, −2.954]** |
| POBS | Major-parent | gene density | −0.171 | 0.029 | <0.001 | 1,599 | −0.003 | [−0.006, −0.001] |
| **POBS** | **Major-parent** | **repeat sequence density** | **−0.347** | **0.120** | **<0.001** | **1,599** | $\mathbf{-6.67\times10^{-7}}$ | $\mathbf{[-1.22 \times 10^{-6}, -1.18 \times 10^{-7}]}$ |
| **POBS** | **Major-parent** | **substitution rate** | **−0.563** | **0.316** | **<0.001** | **1,069** | **−321.172** | **[−507.181, −135.162]** |
| POBS | Major-parent | chromosome size | 0.254 | 0.064 | <0.001 | 1,599 | $1.12\times10^{-9}$ | $[-8.86 \times 10^{-12}, 2.26 \times 10^{-9}]$ |
| **POBS** | **Major-parent** | **nRF** | **−0.487** | **0.237** | **<0.001** | **1,597** | **−1.807** | **[−2.390, −1.224]** |
| **POBS** | **Minor-parent** | **recombination rate** | **0.738** | **0.544** | **<0.001** | **1,494** | $\mathbf{3.12\times10^{8}}$ | $\mathbf{[2.56 \times 10^{8}, 3.67 \times 10^{8}]}$ |
| **POBS** | **Minor-parent** | **GC content** | **0.609** | **0.371** | **<0.001** | **1,599** | **2.353** | **[1.854, 2.853]** |
| POBS | Minor-parent | gene density | 0.238 | 0.056 | <0.001 | 1,599 | 0.003 | [0.001, 0.004] |
| POBS | Minor-parent | repeat sequence density | 0.183 | 0.033 | <0.001 | 1,599 | $2.14\times10^{-7}$ | $[-1.11 \times 10^{-7}, 5.38 \times 10^{-7}]$ |
| **POBS** | **Minor-parent** | **substitution rate** | **0.564** | **0.317** | **<0.001** | **1,069** | **190.734** | **[88.089, 293.378]** |
| POBS | Minor-parent | chromosome size | −0.217 | 0.047 | <0.001 | 1,599 | $-5.85\times10^{-10}$ | $[-1.09 \times 10^{-9}, -8.00 \times 10^{-11}]$ |
| POBS | Minor-parent | nRF | 0.272 | 0.074 | <0.001 | 1,597 | 0.615 | [0.049, 1.181] |
| **POBS** | **Other** | **recombination rate** | **0.396** | **0.156** | **<0.001** | **1,494** | $\mathbf{1.79\times10^{8}}$ | $\mathbf{[7.87 \times 10^{7}, 2.80 \times 10^{8}]}$ |
| **POBS** | **Other** | **GC content** | **0.346** | **0.119** | **<0.001** | **1,599** | **1.344** | **[0.867, 1.821]** |
| POBS | Other | gene density | 0.057 | 0.003 | 0.023 | 1,599 | $6.70\times10^{-4}$ | $[-7.55 \times 10^{-4}, 0.002]$ |
| POBS | Other | repeat sequence density | 0.309 | 0.095 | <0.001 | 1,599 | $3.63\times10^{-7}$ | $[8.67 \times 10^{-8}, 6.40 \times 10^{-7}]$ |
| **POBS** | **Other** | **substitution rate** | **0.355** | **0.125** | **<0.001** | **1,069** | **128.172** | **[34.838, 221.506]** |
| POBS | Other | chromosome size | −0.192 | 0.036 | <0.001 | 1,599 | $-5.19\times10^{-10}$ | $[-1.27 \times 10^{-9}, 2.34 \times 10^{-10}]$ |
| **POBS** | **Other** | **nRF** | **0.473** | **0.223** | **<0.001** | **1,597** | **1.074** | **[0.829, 1.319]** |
| **LMRW** | **Major-parent** | **recombination rate** | **0.492** | **0.241** | **<0.001** | **1,494** | $\mathbf{9.37\times10^{7}}$ | $\mathbf{[5.64 \times 10^{7}, 1.31 \times 10^{8}]}$ |
| **LMRW** | **Major-parent** | **GC content** | **0.463** | **0.214** | **<0.001** | **1,599** | **0.797** | **[0.543, 1.051]** |
| LMRW | Major-parent | gene density | 0.231 | 0.053 | <0.001 | 1,599 | 0.001 | $[6.71 \times 10^{-4}, 0.002]$ |
| LMRW | Major-parent | repeat sequence density | −0.095 | 0.008 | <0.001 | 1,599 | $-4.94\times10^{-8}$ | $[-1.81 \times 10^{-7}, 8.23 \times 10^{-8}]$ |
| LMRW | Major-parent | substitution rate | 0.304 | 0.091 | <0.001 | 1,069 | 47.305 | [14.582, 80.027] |
| LMRW | Major-parent | chromosome size | −0.187 | 0.034 | <0.001 | 1,599 | $-2.24\times10^{-10}$ | $[-5.56 \times 10^{-10}, 1.07 \times 10^{-10}]$ |
| LMRW | Major-parent | nRF | −0.064 | 0.003 | 0.011 | 1,597 | −0.064 | [−0.254, 0.126] |
| LMRW | Minor-parent | recombination rate | $-2.05\times10^{-4}$ | $-6.70\times10^{-4}$ | 0.994 | 1,494 | $-2.72\times10^{4}$ | $[-2.52 \times 10^{7}, 2.52 \times 10^{7}]$ |
| LMRW | Minor-parent | GC content | 0.182 | 0.033 | <0.001 | 1,599 | 0.208 | [0.038, 0.377] |
| LMRW | Minor-parent | gene density | 0.239 | 0.056 | <0.001 | 1,599 | $8.26\times10^{-4}$ | $[4.41 \times 10^{-4}, 0.001]$ |
| LMRW | Minor-parent | repeat sequence density | −0.102 | 0.010 | <0.001 | 1,599 | $-3.53\times10^{-8}$ | $[-8.35 \times 10^{-8}, 1.30 \times 10^{-8}]$ |
| LMRW | Minor-parent | substitution rate | 0.076 | 0.005 | 0.013 | 1,069 | 8.272 | [−6.430, 22.975] |
| LMRW | Minor-parent | chromosome size | −0.076 | 0.005 | 0.002 | 1,599 | $-6.07\times10^{-11}$ | $[-2.30 \times 10^{-10}, 1.09 \times 10^{-10}]$ |
| **LMRW** | **Minor-parent** | **nRF** | **−0.317** | **0.100** | **<0.001** | **1,597** | **−0.212** | **[−0.301, −0.123]** |
| **LMRW** | **Other** | **recombination rate** | **−0.337** | **0.113** | **<0.001** | **1,494** | $\mathbf{-7.77\times10^{7}}$ | $\mathbf{[-1.13 \times 10^{8}, -4.22 \times 10^{7}]}$ |
| **LMRW** | **Other** | **GC content** | **−0.521** | **0.271** | **<0.001** | **1,599** | **−1.092** | **[−1.348, −0.837]** |
| LMRW | Other | gene density | −0.294 | 0.086 | <0.001 | 1,599 | −0.002 | [−0.003, −0.001] |
| LMRW | Other | repeat sequence density | −0.009 | $-5.52\times10^{-4}$ | 0.731 | 1,599 | $-5.47\times10^{-9}$ | $[-1.35 \times 10^{-7}, 1.24 \times 10^{-7}]$ |
| LMRW | Other | substitution rate | −0.298 | 0.088 | <0.001 | 1,069 | −57.843 | [−84.730, −30.956] |
| LMRW | Other | chromosome size | 0.208 | 0.042 | <0.001 | 1,599 | $3.04\times10^{-10}$ | $[-7.42 \times 10^{-11}, 6.82 \times 10^{-10}]$ |
| LMRW | Other | nRF | 0.129 | 0.016 | <0.001 | 1,597 | 0.159 | [−0.086, 0.403] |

[a] PVRT, *Pituophis vertebralis*. PGUT, *Pantherophis guttatus*. POBS, *Pantherophis obsoletus*. LMRW, *Lampropeltis mexicana* + *L. ruthveni* + *L. webbi*. LPOL, *L. polyzona*. LANN, *L. annulata*.

[b] Each topology frequency uses all indexed 10-kb records in its interval. Of 155,773 records per lineage, 954 were unclassified. Other topologies match neither parent. No minimum tree count was imposed.

[c] Each regression includes one predictor and an intercept. $P$ is the two-sided, unadjusted ordinary least squares test of a zero slope. The criterion for a strong association is adjusted $R^2 \geq 0.10$ and $P < 0.01$. $N$ counts intervals.

[d] Pointwise 99% slope confidence intervals (CIs) use CR2 standard errors clustered by chromosome scaffold and Satterthwaite degrees of freedom.

Gene density counts each annotated PanAll1 protein-coding gene once per overlapping 1-Mb interval. All 18 gene-density models use 1,599 raw counts, including the Z chromosome and 18 shorter terminal intervals. See Table S6 for definitions.

### Table S4. Associations between topology frequencies and genomic variables in 1-Mb windows. *(continued)*

| Reticulation[a] | Topology[b] | Genomic variable | Pearson $r$ | Adjusted $R^2$ | $P$[c] | $N$ | Slope | 99% CI[d] |
|---|---|---|---|---|---|---|---|---|
| **LPOL** | **Major-parent** | **recombination rate** | **0.544** | **0.296** | **<0.001** | **1,494** | $\mathbf{2.53×10^{8}}$ | $\mathbf{[1.43 × 10^{8}, 3.63 × 10^{8}]}$ |
| **LPOL** | **Major-parent** | **GC content** | **0.360** | **0.129** | **<0.001** | **1,599** | **1.480** | **[0.835, 2.125]** |
| LPOL | Major-parent | gene density | 0.202 | 0.040 | <0.001 | 1,599 | 0.003 | $[9.44 × 10^{-4}, 0.004]$ |
| LPOL | Major-parent | repeat sequence density | −0.268 | 0.071 | <0.001 | 1,599 | $-3.34×10^{-7}$ | $[-7.19 × 10^{-7}, 5.19 × 10^{-8}]$ |
| LPOL | Major-parent | substitution rate | 0.267 | 0.071 | <0.001 | 1,069 | 89.031 | [−17.102, 195.164] |
| LPOL | Major-parent | chromosome size | −0.215 | 0.046 | <0.001 | 1,599 | $-6.16×10^{-10}$ | $[-1.59 × 10^{-9}, 3.55 × 10^{-10}]$ |
| LPOL | Major-parent | nRF | −0.114 | 0.012 | <0.001 | 1,597 | −0.273 | [−0.827, 0.281] |
| **LPOL** | **Minor-parent** | **recombination rate** | **−0.459** | **0.210** | **<0.001** | **1,494** | $\mathbf{-2.04×10^{8}}$ | $\mathbf{[-3.65 × 10^{8}, -4.25 × 10^{7}]}$ |
| LPOL | Minor-parent | GC content | −0.278 | 0.077 | <0.001 | 1,599 | −1.063 | [−1.657, −0.469] |
| LPOL | Minor-parent | gene density | −0.095 | 0.008 | <0.001 | 1,599 | −0.001 | $[-0.002, -2.09 × 10^{-4}]$ |
| LPOL | Minor-parent | repeat sequence density | 0.176 | 0.030 | <0.001 | 1,599 | $2.04×10^{-7}$ | $[-2.60 × 10^{-7}, 6.68 × 10^{-7}]$ |
| LPOL | Minor-parent | substitution rate | −0.152 | 0.022 | <0.001 | 1,069 | −47.341 | [−182.594, 87.912] |
| LPOL | Minor-parent | chromosome size | 0.185 | 0.034 | <0.001 | 1,599 | $4.93×10^{-10}$ | $[-7.24 × 10^{-10}, 1.71 × 10^{-9}]$ |
| LPOL | Minor-parent | nRF | −0.219 | 0.047 | <0.001 | 1,597 | −0.490 | [−0.834, −0.145] |
| LPOL | Other | recombination rate | −0.088 | 0.007 | <0.001 | 1,494 | $-3.33×10^{7}$ | $[-1.24 × 10^{8}, 5.78 × 10^{7}]$ |
| LPOL | Other | GC content | −0.154 | 0.023 | <0.001 | 1,599 | −0.504 | [−0.951, −0.058] |
| LPOL | Other | gene density | −0.126 | 0.015 | <0.001 | 1,599 | −0.001 | $[-0.002, -1.99 × 10^{-4}]$ |
| LPOL | Other | repeat sequence density | 0.040 | $9.73×10^{-4}$ | 0.110 | 1,599 | $3.98×10^{-8}$ | $[-1.65 × 10^{-7}, 2.45 × 10^{-7}]$ |
| LPOL | Other | substitution rate | −0.144 | 0.020 | <0.001 | 1,069 | −43.956 | [−93.078, 5.166] |
| LPOL | Other | chromosome size | 0.062 | 0.003 | 0.013 | 1,599 | $1.42×10^{-10}$ | $[-3.87 × 10^{-10}, 6.70 × 10^{-10}]$ |
| **LPOL** | **Other** | **nRF** | **0.336** | **0.112** | **<0.001** | **1,597** | **0.646** | **[0.336, 0.956]** |
| **LANN** | **Major-parent** | **recombination rate** | **−0.345** | **0.118** | **<0.001** | **1,494** | $\mathbf{-2.09×10^{8}}$ | $\mathbf{[-4.10 × 10^{8}, -8.13 × 10^{6}]}$ |
| LANN | Major-parent | GC content | −0.071 | 0.004 | 0.005 | 1,599 | −0.364 | [−1.515, 0.787] |
| LANN | Major-parent | gene density | 0.019 | $-2.57×10^{-4}$ | 0.443 | 1,599 | $3.00×10^{-4}$ | [−0.002, 0.002] |
| LANN | Major-parent | repeat sequence density | 0.172 | 0.029 | <0.001 | 1,599 | $2.69×10^{-7}$ | $[-2.33 × 10^{-7}, 7.71 × 10^{-7}]$ |
| LANN | Major-parent | substitution rate | −0.043 | $9.32×10^{-4}$ | 0.158 | 1,069 | −18.636 | [−126.801, 89.529] |
| LANN | Major-parent | chromosome size | −0.063 | 0.003 | 0.012 | 1,599 | $-2.27×10^{-10}$ | $[-1.51 × 10^{-9}, 1.06 × 10^{-9}]$ |
| **LANN** | **Major-parent** | **nRF** | **−0.531** | **0.282** | **<0.001** | **1,597** | **−1.600** | **[−2.150, −1.050]** |
| LANN | Minor-parent | recombination rate | 0.311 | 0.096 | <0.001 | 1,494 | $3.35×10^{7}$ | $[2.26 × 10^{7}, 4.44 × 10^{7}]$ |
| LANN | Minor-parent | GC content | 0.077 | 0.005 | 0.002 | 1,599 | 0.070 | [−0.010, 0.151] |
| LANN | Minor-parent | gene density | 0.004 | $-6.11×10^{-4}$ | 0.875 | 1,599 | $1.09×10^{-5}$ | $[-3.50 × 10^{-4}, 3.71 × 10^{-4}]$ |
| LANN | Minor-parent | repeat sequence density | −0.162 | 0.026 | <0.001 | 1,599 | $-4.48×10^{-8}$ | $[-9.24 × 10^{-8}, 2.93 × 10^{-9}]$ |
| LANN | Minor-parent | substitution rate | 0.097 | 0.009 | 0.001 | 1,069 | 8.467 | [−2.352, 19.286] |
| LANN | Minor-parent | chromosome size | −0.082 | 0.006 | 0.001 | 1,599 | $-5.21×10^{-11}$ | $[-1.77 × 10^{-10}, 7.25 × 10^{-11}]$ |
| LANN | Minor-parent | nRF | −0.065 | 0.004 | 0.009 | 1,597 | −0.035 | [−0.153, 0.084] |
| **LANN** | **Other** | **recombination rate** | **0.323** | **0.104** | **<0.001** | **1,494** | $\mathbf{1.91×10^{8}}$ | $\mathbf{[-1.43 × 10^{7}, 3.97 × 10^{8}]}$ |
| LANN | Other | GC content | 0.041 | 0.001 | 0.099 | 1,599 | 0.206 | [−0.904, 1.317] |
| LANN | Other | gene density | −0.010 | $-5.31×10^{-4}$ | 0.696 | 1,599 | $-1.49×10^{-4}$ | [−0.002, 0.002] |
| LANN | Other | repeat sequence density | −0.207 | 0.042 | <0.001 | 1,599 | $-3.14×10^{-7}$ | $[-8.13 × 10^{-7}, 1.84 × 10^{-7}]$ |
| LANN | Other | substitution rate | 0.019 | $-5.74×10^{-4}$ | 0.534 | 1,069 | 7.903 | [−95.098, 110.905] |
| LANN | Other | chromosome size | 0.085 | 0.007 | <0.001 | 1,599 | $2.98×10^{-10}$ | $[-9.39 × 10^{-10}, 1.53 × 10^{-9}]$ |
| **LANN** | **Other** | **nRF** | **0.517** | **0.267** | **<0.001** | **1,597** | **1.518** | **[1.001, 2.034]** |

[a] PVRT, *Pituophis vertebralis*. PGUT, *Pantherophis guttatus*. POBS, *Pantherophis obsoletus*. LMRW, *Lampropeltis mexicana* + *L. ruthveni* + *L. webbi*. LPOL, *L. polyzona*. LANN, *L. annulata*.

[b] Each topology frequency uses all indexed 10-kb records in its interval. Of 155,773 records per lineage, 954 were unclassified. Other topologies match neither parent. No minimum tree count was imposed.

[c] Each regression includes one predictor and an intercept. $P$ is the two-sided, unadjusted ordinary least squares test of a zero slope. The criterion for a strong association is adjusted $R^2 ≥ 0.10$ and $P < 0.01$. $N$ counts intervals.

[d] Pointwise 99% slope confidence intervals (CIs) use CR2 standard errors clustered by chromosome scaffold and Satterthwaite degrees of freedom.

Gene density counts each annotated PanAll1 protein-coding gene once per overlapping 1-Mb interval. All 18 gene-density models use 1,599 raw counts, including the Z chromosome and 18 shorter terminal intervals. See Table S6 for definitions.

### Table S5. Multinomial logistic regression results for 10-kb window topologies.

| Reticulation[a] | Predictor / contrast[b] | Mean OR[c] | 95% CI[d] |
| --- | --- | --- | --- |
| PVRT | chromosome size | 0.858 | [0.738, 1.009] |
| PGUT | chromosome size | 1.115 | [1.013, 1.181] |
| POBS | chromosome size | 0.998 | [0.950, 1.037] |
| LMRW | chromosome size | 1.037 | [0.957, 1.168] |
| LPOL | chromosome size | 0.997 | [0.925, 1.061] |
| LANN | chromosome size | 0.930 | [0.807, 1.069] |
| PVRT | GC content | 0.931 | [0.808, 1.051] |
| PGUT | GC content | 1.606 | [1.452, 1.797] |
| POBS | GC content | 0.619 | [0.561, 0.710] |
| LMRW | GC content | 1.058 | [0.879, 1.256] |
| LPOL | GC content | 1.256 | [1.153, 1.393] |
| LANN | GC content | 0.950 | [0.808, 1.018] |
| PVRT | gene density | 0.932 | [0.794, 1.010] |
| PGUT | gene density | 1.068 | [1.005, 1.149] |
| POBS | gene density | 0.813 | [0.746, 0.889] |
| LMRW | gene density | 0.991 | [0.877, 1.073] |
| LPOL | gene density | 0.993 | [0.896, 1.038] |
| LANN | gene density | 1.048 | [0.978, 1.272] |
| PVRT | recombination rate | 0.802 | [0.707, 0.956] |
| PGUT | recombination rate | 1.276 | [1.194, 1.369] |
| POBS | recombination rate | 0.596 | [0.549, 0.649] |
| LMRW | recombination rate | 1.174 | [1.012, 1.421] |
| LPOL | recombination rate | 1.222 | [1.129, 1.322] |
| LANN | recombination rate | 0.799 | [0.690, 0.938] |
| PVRT | repeat sequence density | 0.953 | [0.774, 1.028] |
| PGUT | repeat sequence density | 0.864 | [0.789, 0.953] |
| POBS | repeat sequence density | 0.675 | [0.602, 0.769] |
| LMRW | repeat sequence density | 1.070 | [0.911, 1.302] |
| LPOL | repeat sequence density | 0.867 | [0.792, 0.949] |
| LANN | repeat sequence density | 1.083 | [0.989, 1.299] |
| PVRT | substitution rate | 0.955 | [0.751, 1.092] |
| PGUT | substitution rate | 1.107 | [0.936, 1.489] |
| POBS | substitution rate | 0.810 | [0.572, 0.991] |
| LMRW | substitution rate | 1.065 | [0.830, 1.904] |
| LPOL | substitution rate | 1.021 | [0.956, 1.199] |
| LANN | substitution rate | 1.128 | [0.764, 2.089] |
| PVRT | Z-chromosome/autosomes | NE | — |
| PGUT | Z-chromosome/autosomes | 0.305 | [0.204, 0.431] |
| POBS | Z-chromosome/autosomes | 1.771 | [0.993, 4.114] |
| LMRW | Z-chromosome/autosomes | 0.548 | [0.122, 1.021] |
| LPOL | Z-chromosome/autosomes | 0.337 | [0.207, 0.469] |
| LANN | Z-chromosome/autosomes | NE | — |

[a] PVRT, *Pituophis vertebralis*. PGUT, *Pantherophis guttatus*. POBS, *Pantherophis obsoletus*. LMRW, *Lampropeltis mexicana* + *L. ruthveni* + *L. webbi*. LPOL, *L. polyzona*. LANN, *L. annulata*.

[b] We used full model averaging over 127 models with Akaike information criterion (AIC) weights, setting absent coefficients to zero. Continuous predictors use z-scores. Gene density counts each gene once per overlapping 10-kb window.

[c] All odds ratios (ORs) compare major-parent topology with minor-parent topology. Each of 100 bootstrap samples contained 5,000 windows drawn with replacement from 111,616 windows. Mean OR is the arithmetic mean across samples. The 95% confidence interval (CI) uses the bootstrap percentiles.

[d] NE means not estimable. Nine PVRT and three LANN bootstrap samples had no minor-parent trees on Z, leaving the Z effect unbounded. We retained every sample and used limiting slopes and nominal AIC penalties for the other terms. Dashes mark the corresponding unavailable intervals.

### Table S6. Definitions of genomic variables and topology summaries.

| Variable | Data type | Unit / range / levels | Genomic scale | Analysis[a] | Definition[b] |
|---|---|---|---|---|---|
| Chromosome type | Categorical | Autosome; Z chromosome | 10 kb | MLR | Whether the chromosome containing the window is an autosome or the Z sex chromosome. |
| Chromosome size | Integer | bp | 10 kb; 1 Mb | LR, MLR | Length of the chromosome containing the genomic window, from the PanAll1 assembly report. |
| Gene density (analysis-specific) | Integer in S3 and S4, continuous in S5 | Genes per interval (S3 and S4) or standard deviations (S5) | 10 kb; 1 Mb | LR (S3, S4); MLR (S5) | Count each annotated gene once in each interval it overlaps.<br>S3 uses the archived PanAll1 gene count per 10-kb window (gene.count).<br>S4 counts unique genes directly in each 1-Mb interval (gene.count.unique.1Mb), retaining raw counts for short terminal intervals.<br>S5 uses standardized 10-kb counts (gene.count.zscore). Each odds ratio represents a one-SD increase. |
| Repeat density (repetitive bases) | Integer | bp | 10 kb; 1 Mb | LR, MLR | Number of bases annotated as repetitive that overlap the interval in the PanAll1 annotation. |
| Alignment GC content | Continuous | 0–1 | 10 kb; 1 Mb | LR, MLR | Proportion of aligned nucleotide sites represented by guanine or cytosine. |
| Substitution rate | Continuous | Substitutions per year (window-wide) | 10 kb; 1 Mb | LR, MLR | Sum of window-tree branch lengths (substitutions/site) × alignment width (sites) / sum of species-timetree branch lengths (years). For 1-Mb intervals, mean of the constituent 10-kb values. |
| Recombination rate | Continuous | ReLERNN per-base rate | 10 kb; 1 Mb | LR, MLR | January 2026 *Pantherophis obsoletus* ReLERNN rates were mapped from 16 kb to 10 kb by overlap-weighted averaging. For each 1-Mb interval, take the arithmetic mean over all 10-kb windows in the chromosome-assigned index, including those without a retained or complete tree. Zero rates count. A missing rate in any indexed window makes the interval mean unavailable. |
| Normalized Robinson–Foulds distance (nRF) | Continuous | 0–1 | 10 kb and 1 Mb | LR | Match the 57 tip labels of each complete 10-kb tree to the ASTRAL window species tree. For these unrooted trees, divide the number of unshared internal bipartitions across both trees by 108 (54 per tree). Zero indicates identical topologies and one indicates no shared splits. The 1-Mb mean is the arithmetic mean of all complete trees’ nRF values, regardless of rate availability. It requires at least one complete tree. |
| Reticulation topology | Categorical | Major-parent; minor-parent; other | 10 kb | MLR | Classification of the window tree by agreement with the alternative parental topologies at each reticulation. Other topologies match neither parent. Topology support is not a direct ancestry estimate. |
| Parsimony-informative sites (PIS) | Integer count or continuous mean | Number of sites | 10 kb; 1 Mb | LR | Count parsimony-informative sites in each 10-kb alignment. For the 1-Mb nRF model, average counts over the same complete window trees used for mean nRF. |
| Major-parent topology frequency | Continuous | 0–1 | 1 Mb | LR | For each reticulation, divide the number of 10-kb records assigned to the major-parent topology by all records in the interval, including unclassified records. |
| Minor-parent topology frequency | Continuous | 0–1 | 1 Mb | LR | For each reticulation, divide the number of 10-kb records assigned to the minor-parent topology by all records in the interval, including unclassified records. |
| Other topology frequency | Continuous | 0–1 | 1 Mb | LR | For each reticulation, divide the number of 10-kb records classified as matching neither parental topology by all records in the interval, including unclassified records. |

[a] LR and MLR denote linear and multinomial logistic regression. GC is guanine plus cytosine. Lengths are in base pairs (bp), kilobases (kb), or megabases (Mb). SD denotes standard deviation.

[b] The S3 and S4 gene counts refer to different interval sizes. A gene spanning several 10-kb windows contributes once to the count for a given 1-Mb interval in S4. S5 uses standardized 10-kb counts.

### Table S7. Completeness of the 53 newly assembled genomes based on BUSCO.

| Taxon | Sample ID[a] | Complete BUSCOs (%)[b] |
| --- | --- | ---: |
| *Arizona elegans* | AMNH R-177707 | 93.2 |
| *Bogertophis rosaliae* | MVZ:Herp:218025 | 90.9 |
| *Bogertophis subocularis* | EAM 200 | 69.9 |
| *Cemophora coccinea* | KU 289521 | 93.4 |
| *Coronella girondica* | MVZ:Herp:232085 | 93.2 |
| *Elaphe carinata* | CAS 214894 | 93.0 |
| *Elaphe climacophora* | LSUMZ:herpsTissues:8560 | 93.2 |
| *Elaphe dione* | CAS 238816 | 93.2 |
| *Euprepiophis mandarinus* | CAS 224384 | 93.1 |
| *Lampropeltis abnorma* | AMNH R-502309 | 93.0 |
| *Lampropeltis alterna* | AMNH R-500661 | 93.0 |
| *Lampropeltis annulata* | RH 11 | 93.1 |
| *Lampropeltis californiae* | CAS 263140 | 93.3 |
| *Lampropeltis calligaster* | KU 332065 | 93.0 |
| *Lampropeltis elapsoides* | NCSM 74542 | 93.1 |
| *Lampropeltis extenuata* | FLMNH 179290 | 93.2 |
| *Lampropeltis gentilis* | AMNH R-179189 | 93.5 |
| *Lampropeltis getula* | FLMNH 173210 | 88.0 |
| *Lampropeltis holbrooki* | FHSM 15645 | 91.9 |
| *Lampropeltis knoblochi* | AMNH R-500789 | 92.5 |
| *Lampropeltis mexicana* | AMNH R-500763 | 88.8 |
| *Lampropeltis micropholis* | USNM 578513 | 86.6 |
| *Lampropeltis multifasciata* | MVZ:Herp:229883 | 93.2 |
| *Lampropeltis nigra* | FHSM 9864 | 92.7 |
| *Lampropeltis occipitolineata* | AMNH R-500667 | 90.4 |
| *Lampropeltis polyzona* | AMNH R-502891 | 93.3 |
| *Lampropeltis pyromelana* | AMNH R-500794 | 93.3 |
| *Lampropeltis rhombomaculata* | MVZ:Herp:175969 | 91.9 |
| *Lampropeltis ruthveni* | AMNH R-500807 | 91.8 |
| *Lampropeltis splendida* | AMNH R-500739 | 90.0 |
| *Lampropeltis triangulum* | SR 1453 | 89.9 |
| *Lampropeltis webbi* | AMNH R-500849 | 92.4 |
| *Lampropeltis zonata* | AMNH R-500851 | 93.3 |
| *Oocatochus rufodorsatus* | LSUMZ H-6812 | 90.3 |
| *Pantherophis alleghaniensis* | AMNH R-177539 | 90.5 |
| *Pantherophis bairdi* | AMNH R-177733 | 90.5 |
| *Pantherophis emoryi* | KU 276489 | 92.5 |
| *Pantherophis obsoletus* | AMNH R-501363 | 92.6 |
| *Pantherophis quadrivittatus* | AMNH R-501162 | 89.6 |
| *Pantherophis slowinskii* | LSUMZ 99213 | 90.8 |
| *Pantherophis vulpinus* | SR 1274 | 92.7 |
| *Pituophis catenifer sayi* | AMNH R-502452 | 91.9 |
| *Pituophis deppei* | MVZ:Herp:164796 | 93.4 |
| *Pituophis lineaticollis* | MVZ:Herp:164795 | 92.5 |
| *Pituophis melanoleucus* | AMNH R-177030 | 91.7 |
| *Pituophis ruthveni* | FLMNH 164295 | 91.0 |
| *Pituophis vertebralis* | EAM 858 | 93.3 |
| *Pseudelaphe flavirufa* | LSUMZ H-7975 | 92.5 |
| *Rhinocheilus lecontei* (Eastern) | AMNH R-177748 | 45.8 |
| *Rhinocheilus lecontei* (Western) | AMNH R-502405 | 93.1 |
| *Senticolis triaspis intermedia* | EAM 347 | 93.0 |
| *Senticolis triaspis triaspis* | MVZ:Herp:207362 | 92.9 |
| *Zamenis longissimus* | CAS 173169 | 92.2 |

[a] Sample IDs follow Table S1. Archived BUSCO assessments link each taxon and Sample ID to its original assembly label. The four reused genomes and the PanAll1 reference are excluded.

[b] BUSCO (Benchmarking Universal Single-Copy Orthologs) v5.8.0 ran on Galaxy with MetaEuk and sauropsida_odb10 (8 January 2024). Completeness is the percentage of 7,480 groups classified as complete. Single-copy and duplicated groups each count once.

### Table S8. Repeat composition of the 53 newly assembled genomes.

| Taxon | Sample ID[a] | Repetitive (%)[b] | Interspersed repeats (%) | Tandem repeats (%) | Low complexity (%) |
| --- | --- | ---: | ---: | ---: | ---: |
| *Arizona elegans* | AMNH R-177707 | 50.7 | 48.0 | 2.3 | 0.3 |
| *Bogertophis rosaliae* | MVZ:Herp:218025 | 44.2 | 42.2 | 1.7 | 0.3 |
| *Bogertophis subocularis* | EAM 200 | 44.1 | 43.5 | 0.6 | |
| *Cemophora coccinea* | KU 289521 | 47.0 | 44.7 | 2.0 | 0.3 |
| *Coronella girondica* | MVZ:Herp:232085 | 43.9 | 41.6 | 2.0 | 0.3 |
| *Elaphe carinata* | CAS 214894 | 43.4 | 41.1 | 2.0 | 0.3 |
| *Elaphe climacophora* | LSUMZ:herpsTissues:8560 | 42.8 | 40.5 | 2.0 | 0.3 |
| *Elaphe dione* | CAS 238816 | 42.0 | 40.0 | 1.8 | 0.3 |
| *Euprepiophis mandarinus* | CAS 224384 | 43.0 | 40.7 | 1.9 | 0.3 |
| *Lampropeltis abnorma* | AMNH R-502309 | 46.2 | 44.0 | 1.9 | 0.3 |
| *Lampropeltis alterna* | AMNH R-500661 | 45.8 | 43.5 | 1.9 | 0.3 |
| *Lampropeltis annulata* | RH 11 | 47.3 | 44.9 | 2.1 | 0.3 |
| *Lampropeltis californiae* | CAS 263140 | 46.8 | 44.5 | 1.9 | 0.3 |
| *Lampropeltis calligaster* | KU 332065 | 46.5 | 44.1 | 2.0 | 0.3 |
| *Lampropeltis elapsoides* | NCSM 74542 | 46.1 | 43.9 | 1.9 | 0.3 |
| *Lampropeltis extenuata* | FLMNH 179290 | 47.3 | 44.9 | 2.1 | 0.3 |
| *Lampropeltis gentilis* | AMNH R-179189 | 55.4 | 52.5 | 2.4 | 0.4 |
| *Lampropeltis getula* | FLMNH 173210 | 46.7 | 44.5 | 1.9 | 0.3 |
| *Lampropeltis holbrooki* | FHSM 15645 | 46.1 | 43.8 | 1.8 | 0.3 |
| *Lampropeltis knoblochi* | AMNH R-500789 | 46.5 | 44.2 | 2.0 | 0.3 |
| *Lampropeltis mexicana* | AMNH R-500763 | 43.8 | 41.8 | 1.7 | 0.3 |
| *Lampropeltis micropholis* | USNM 578513 | 43.8 | 41.8 | 1.7 | 0.3 |
| *Lampropeltis multifasciata* | MVZ:Herp:229883 | 47.9 | 45.4 | 2.2 | 0.3 |
| *Lampropeltis nigra* | FHSM 9864 | 45.8 | 43.7 | 1.9 | 0.3 |
| *Lampropeltis occipitolineata* | AMNH R-500667 | 45.4 | 44.2 | 1.1 | 0.1 |
| *Lampropeltis polyzona* | AMNH R-502891 | 46.9 | 44.6 | 2.0 | 0.3 |
| *Lampropeltis pyromelana* | AMNH R-500794 | 47.0 | 44.8 | 1.9 | 0.3 |
| *Lampropeltis rhombomaculata* | MVZ:Herp:175969 | 45.3 | 43.1 | 1.9 | 0.3 |
| *Lampropeltis ruthveni* | AMNH R-500807 | 45.7 | 43.5 | 1.9 | 0.3 |
| *Lampropeltis splendida* | AMNH R-500739 | 45.6 | 43.4 | 1.9 | 0.3 |
| *Lampropeltis triangulum* | SR 1453 | 44.3 | 42.3 | 1.8 | 0.3 |
| *Lampropeltis webbi* | AMNH R-500849 | 46.5 | 44.2 | 1.9 | 0.3 |
| *Lampropeltis zonata* | AMNH R-500851 | 47.3 | 44.9 | 2.1 | 0.3 |
| *Oocatochus rufodorsatus* | LSUMZ H-6812 | 41.0 | 38.9 | 1.8 | 0.3 |
| *Pantherophis alleghaniensis* | AMNH R-177539 | 53.8 | 50.2 | 3.1 | 0.5 |
| *Pantherophis bairdi* | AMNH R-177733 | 51.2 | 48.0 | 2.7 | 0.5 |
| *Pantherophis emoryi* | KU 276489 | 43.8 | 41.8 | 1.7 | 0.3 |
| *Pantherophis obsoletus* | AMNH R-501363 | 47.7 | 45.2 | 2.2 | 0.3 |
| *Pantherophis quadrivittatus* | AMNH R-501162 | 49.0 | 46.1 | 2.5 | 0.4 |
| *Pantherophis slowinskii* | LSUMZ 99213 | 43.1 | 41.2 | 1.6 | 0.3 |
| *Pantherophis vulpinus* | SR 1274 | 46.8 | 44.4 | 2.1 | 0.3 |
| *Pituophis catenifer sayi* | AMNH R-502452 | 43.8 | 41.8 | 1.7 | 0.3 |
| *Pituophis deppei* | MVZ:Herp:164796 | 47.6 | 45.1 | 2.2 | 0.3 |
| *Pituophis lineaticollis* | MVZ:Herp:164795 | 46.6 | 44.3 | 2.0 | 0.3 |
| *Pituophis melanoleucus* | AMNH R-177030 | 43.5 | 41.5 | 1.7 | 0.3 |
| *Pituophis ruthveni* | FLMNH 164295 | 45.5 | 43.2 | 2.0 | 0.3 |
| *Pituophis vertebralis* | EAM 858 | 45.9 | 43.7 | 1.9 | 0.3 |
| *Pseudelaphe flavirufa* | LSUMZ H-7975 | 45.1 | 42.8 | 1.9 | 0.3 |
| *Rhinocheilus lecontei* (Eastern) | AMNH R-177748 | 51.6 | 49.2 | 2.1 | 0.3 |
| *Rhinocheilus lecontei* (Western) | AMNH R-502405 | 46.4 | 45.6 | 0.7 | 0.0 |
| *Senticolis triaspis intermedia* | EAM 347 | 44.4 | 42.2 | 1.9 | 0.3 |
| *Senticolis triaspis triaspis* | MVZ:Herp:207362 | 44.3 | 42.2 | 1.8 | 0.3 |
| *Zamenis longissimus* | CAS 173169 | 38.7 | 36.8 | 1.7 | 0.3 |

[a] Sample IDs follow Table S1. The Analysis Scripts and Source Data archive links each taxon and Sample ID to the original assembly label and full repeat classification.

[b] RepeatMasker v4.1.2-pl estimates are percentages of the assembly. Repetitive is total repeat content. A blank indicates an unreported value.

**Table S9. Recombination rate and chromosome type in 10-kb windows.**

| Reported contrast | OR[a] | 95% CI |
| --- | --- | --- |
| **Z chromosome/autosomes** | **0.12** | **[0.120, 0.130]** |

[a] OR denotes the odds ratio and CI the confidence interval. Table S5 reports the separate topology regressions.

The bold row highlights the odds ratio whose 95% CI excludes 1.

### Table S10. Additional linear regressions.

| Response | Predictor | Scale | $N$ | Pearson $r$ | Adjusted $R^2$ | $P$ | Slope | 99% CI |
|---|---|---|---:|---:|---:|---:|---:|:---:|
| Complete BUSCOs (%) | Repetitive sequence (%) | Assemblies[a] | 53 | −0.180 | 0.014 | 0.196 | −0.446 | [−1.358, 0.466] |
| **Genome-wide gCF** | **Stem branch length (Myr)** | **Timetree branches** | **54** | **0.756** | **0.564** | **<0.001** | | **—** |
| Genome-wide gCF | Node age (Ma) | Timetree nodes | 54 | 0.002 | −0.019 | 0.991 | | — |
| QD | Node age (Ma) | Timetree nodes | 54 | −0.130 | −0.002 | 0.351 | | — |
| QD | Branch length (Myr) | Timetree branches | 54 | 0.176 | 0.012 | 0.204 | | — |
| QD | Branch length (coalescent units) | Branches of the 10-kb window species tree | 54 | 0.321 | 0.086 | 0.018 | | — |
| Window nRF | PIS | 10-kb windows[b] | 123,060 | −0.231 | 0.053 | <0.001 | $-1.05 \times 10^{-4}$ | $[-2.63 \times 10^{-4}, 5.44 \times 10^{-5}]$ |
| Window nRF | PIS | 10-kb windows[c] | 114,983 | −0.106 | 0.011 | <0.001 | $-4.82 \times 10^{-5}$ | $[-8.25 \times 10^{-5}, -1.39 \times 10^{-5}]$ |
| Mean nRF | Mean PIS | 1-Mb windows[d] | 1,597 | 0.036 | $6.86 \times 10^{-4}$ | 0.148 | $1.74 \times 10^{-5}$ | $[-1.06 \times 10^{-4}, 1.40 \times 10^{-4}]$ |

[a] Each assembly contributes one pair of values from Tables S7 and S8. The slope and 99% confidence interval (CI) use ordinary least squares.

[b] The sensitivity analysis includes unplaced sequence and spans 97 scaffolds.

[c] The primary 10-kb analysis uses only the 18 chromosome scaffolds.

[d] Mean nRF and mean PIS use all complete 57-taxon trees in each chromosome interval, regardless of rate availability.

$P$ is the unadjusted, two-sided ordinary least squares test of a zero slope. Window nRF compares each complete 10-kb tree with the species tree. For nRF, the pointwise 99% slope confidence intervals (CIs) use CR2 standard errors clustered by scaffold and Satterthwaite degrees of freedom. Dashes and blank cells indicate unreported slopes or intervals.

gCF, gene concordance factor; nRF, normalized Robinson–Foulds distance; PIS, parsimony-informative sites; QD, quartet differential; Ma, millions of years ago; Myr, millions of years.

$QD = 1 - |n_2 - n_3|/(n_2 + n_3)$, where $n_2$ and $n_3$ count the two discordant quartet resolutions.

Bold type indicates a strong association (adjusted $R^2 \geq 0.10$ and $P < 0.01$).

### Table S11. Branch-specific regressions of 1-Mb gCF on mean parsimony-informative site count (PIS).

| Taxa defining each clade by their MRCA[a] | $N$[b] | Pearson $r$ | Adjusted $R^2$ | $P$[c] |
| --- | ---: | ---: | ---: | ---: |
| *Lampropeltis zonata*, *Lampropeltis multifasciata* | 1,684 | 0.273 | 0.074 | <0.001 |
| *Lampropeltis knoblochi*, *Lampropeltis pyromelana* | 1,684 | 0.136 | 0.018 | <0.001 |
| ***Lampropeltis multifasciata*, *Lampropeltis knoblochi*** | **1,684** | **0.370** | **0.137** | **<0.001** |
| *Lampropeltis mexicana*, *Lampropeltis webbi* | 1,684 | 0.085 | 0.007 | <0.001 |
| *Lampropeltis mexicana*, *Lampropeltis ruthveni* | 1,684 | 0.101 | 0.010 | <0.001 |
| *Lampropeltis knoblochi*, *Lampropeltis mexicana* | 1,684 | 0.103 | 0.010 | <0.001 |
| *Lampropeltis knoblochi*, *Lampropeltis alterna* | 1,684 | 0.033 | $4.85 \times 10^{-4}$ | 0.178 |
| *Lampropeltis abnorma*, *Lampropeltis micropholis* | 1,684 | 0.201 | 0.040 | <0.001 |
| ***Lampropeltis abnorma*, *Lampropeltis polyzona*** | **1,684** | **0.318** | **0.101** | **<0.001** |
| *Lampropeltis alterna*, *Lampropeltis abnorma* | 1,684 | 0.184 | 0.033 | <0.001 |
| *Lampropeltis gentilis*, *Lampropeltis annulata* | 1,684 | −0.027 | $1.10 \times 10^{-4}$ | 0.276 |
| *Lampropeltis elapsoides*, *Lampropeltis triangulum* | 1,684 | 0.266 | 0.070 | <0.001 |
| *Lampropeltis annulata*, *Lampropeltis elapsoides* | 1,684 | 0.121 | 0.014 | <0.001 |
| *Lampropeltis abnorma*, *Lampropeltis annulata* | 1,684 | 0.116 | 0.013 | <0.001 |
| *Lampropeltis holbrooki*, *Lampropeltis nigra* | 1,684 | −0.037 | $7.42 \times 10^{-4}$ | 0.134 |
| *Lampropeltis holbrooki*, *Lampropeltis getula* | 1,684 | 0.144 | 0.020 | <0.001 |
| *Lampropeltis splendida*, *Lampropeltis californiae* | 1,684 | 0.117 | 0.013 | <0.001 |
| *Lampropeltis getula*, *Lampropeltis californiae* | 1,684 | 0.163 | 0.026 | <0.001 |
| *Lampropeltis rhombomaculata*, *Lampropeltis occipitolineata* | 1,684 | 0.015 | $-3.61 \times 10^{-4}$ | 0.531 |
| *Lampropeltis occipitolineata*, *Lampropeltis calligaster* | 1,684 | 0.214 | 0.045 | <0.001 |
| ***Lampropeltis calligaster*, *Lampropeltis extenuata*** | **1,684** | **0.407** | **0.165** | **<0.001** |
| ***Lampropeltis californiae*, *Lampropeltis calligaster*** | **1,684** | **0.478** | **0.228** | **<0.001** |
| ***Lampropeltis abnorma*, *Lampropeltis californiae*** | **1,684** | **0.362** | **0.130** | **<0.001** |
| ***Lampropeltis abnorma*, *Cemophora coccinea*** | **1,684** | **0.347** | **0.120** | **<0.001** |
| *Rhinocheilus lecontei* Eastern, *Rhinocheilus lecontei* Western | 1,684 | 0.050 | 0.002 | 0.041 |
| *Cemophora coccinea*, *Rhinocheilus lecontei* Eastern | 1,684 | 0.145 | 0.020 | <0.001 |
| ***Arizona elegans* Western, *Arizona elegans* Eastern** | **1,684** | **0.422** | **0.178** | **<0.001** |
| *Cemophora coccinea*, *Arizona elegans* Eastern | 1,684 | −0.027 | $1.60 \times 10^{-4}$ | 0.260 |
| *Pituophis catenifer annectens*, *Pituophis catenifer pumilus* | 1,684 | 0.103 | 0.010 | <0.001 |
| *Pituophis catenifer annectens*, *Pituophis vertebralis* | 1,684 | 0.050 | 0.002 | 0.039 |
| *Pituophis melanoleucus*, *Pituophis ruthveni* | 1,684 | 0.030 | $2.92 \times 10^{-4}$ | 0.222 |
| *Pituophis melanoleucus*, *Pituophis catenifer sayi* | 1,684 | 0.265 | 0.070 | <0.001 |
| *Pituophis catenifer annectens*, *Pituophis catenifer sayi* | 1,684 | −0.142 | 0.020 | <0.001 |
| *Pituophis deppei*, *Pituophis lineaticollis* | 1,684 | 0.230 | 0.052 | <0.001 |
| *Pituophis catenifer annectens*, *Pituophis deppei* | 1,684 | −0.028 | $2.00 \times 10^{-4}$ | 0.248 |
| *Pantherophis obsoletus*, *Pantherophis bairdi* | 1,684 | −0.004 | $-5.77 \times 10^{-4}$ | 0.863 |
| ***Pantherophis quadrivittatus*, *Pantherophis alleghaniensis*** | **1,684** | **0.325** | **0.105** | **<0.001** |
| *Pantherophis bairdi*, *Pantherophis alleghaniensis* | 1,684 | −0.019 | $-2.19 \times 10^{-4}$ | 0.427 |
| *Pantherophis alleghaniensis*, *Pantherophis vulpinus* | 1,684 | 0.181 | 0.032 | <0.001 |
| *Pantherophis emoryi*, *Pantherophis slowinskii* | 1,684 | 0.210 | 0.043 | <0.001 |
| *Pantherophis emoryi*, *Pantherophis guttatus* | 1,684 | 0.254 | 0.064 | <0.001 |
| *Pantherophis alleghaniensis*, *Pantherophis emoryi* | 1,684 | 0.068 | 0.004 | 0.005 |
| *Pituophis catenifer annectens*, *Pantherophis alleghaniensis* | 1,684 | 0.202 | 0.040 | <0.001 |
| ***Arizona elegans* Eastern, *Pantherophis alleghaniensis*** | **1,684** | **0.326** | **0.106** | **<0.001** |
| *Bogertophis rosaliae*, *Bogertophis subocularis* | 1,684 | 0.091 | 0.008 | <0.001 |
| *Bogertophis rosaliae*, *Pseudelaphe flavirufa* | 1,684 | 0.241 | 0.058 | <0.001 |
| ***Arizona elegans* Eastern, *Bogertophis rosaliae*** | **1,684** | **0.357** | **0.127** | **<0.001** |
| *Senticolis triaspis* Northern, *Senticolis triaspis* Southern | 1,684 | 0.270 | 0.073 | <0.001 |
| ***Arizona elegans* Eastern, *Senticolis triaspis* Northern** | **1,684** | **0.374** | **0.139** | **<0.001** |
| *Oocatochus rufodorsatus*, *Coronella girondica* | 1,684 | 0.118 | 0.013 | <0.001 |
| *Elaphe carinata*, *Elaphe dione* | 1,684 | 0.160 | 0.025 | <0.001 |
| ***Elaphe climacephora*, *Elaphe carinata*** | **1,684** | **0.520** | **0.270** | **<0.001** |
| *Coronella girondica*, *Elaphe carinata* | 1,684 | 0.289 | 0.083 | <0.001 |
| *Arizona elegans* Eastern, *Coronella girondica* | 1,684 | −0.013 | $-4.19 \times 10^{-4}$ | 0.587 |

[a] MRCA denotes the most recent common ancestor. The gene concordance factor (gCF) is the fraction of complete 57-taxon 10-kb trees in an interval that contain the branch.

[b] Each of the $N$ intervals has at least 16 complete trees. Mean parsimony-informative site count (PIS) uses all complete trees in the interval.

[c] Each interval has equal weight. $P$ tests for a zero slope (two-sided ordinary least squares with an intercept, unadjusted). Bold rows indicate strong associations based on unrounded adjusted $R^2 \geq 0.10$ and $P \leq 0.01$.

### Table S12. Branch-specific regressions of 1-Mb gCF on mean recombination rate.

| Taxa defining each clade by their MRCA[a] | $N$[b] | Pearson $r$ | Adjusted $R^2$ | $P$[c] |
| --- | ---: | ---: | ---: | ---: |
| ***Lampropeltis zonata*, *Lampropeltis multifasciata*** | **1,453** | **0.411** | **0.168** | **<0.001** |
| *Lampropeltis knoblochi*, *Lampropeltis pyromelana* | 1,453 | 0.040 | $9.31 \times 10^{-4}$ | 0.125 |
| ***Lampropeltis multifasciata*, *Lampropeltis knoblochi*** | **1,453** | **0.594** | **0.352** | **<0.001** |
| *Lampropeltis mexicana*, *Lampropeltis webbi* | 1,453 | −0.233 | 0.054 | <0.001 |
| ***Lampropeltis mexicana*, *Lampropeltis ruthveni*** | **1,453** | **−0.421** | **0.176** | **<0.001** |
| *Lampropeltis knoblochi*, *Lampropeltis mexicana* | 1,453 | −0.093 | 0.008 | <0.001 |
| ***Lampropeltis knoblochi*, *Lampropeltis alterna*** | **1,453** | **−0.463** | **0.214** | **<0.001** |
| ***Lampropeltis abnorma*, *Lampropeltis micropholis*** | **1,453** | **0.553** | **0.306** | **<0.001** |
| *Lampropeltis abnorma*, *Lampropeltis polyzona* | 1,453 | 0.052 | 0.002 | 0.047 |
| *Lampropeltis alterna*, *Lampropeltis abnorma* | 1,453 | −0.210 | 0.043 | <0.001 |
| ***Lampropeltis gentilis*, *Lampropeltis annulata*** | **1,453** | **−0.337** | **0.113** | **<0.001** |
| ***Lampropeltis elapsoides*, *Lampropeltis triangulum*** | **1,453** | **0.566** | **0.320** | **<0.001** |
| *Lampropeltis annulata*, *Lampropeltis elapsoides* | 1,453 | 0.076 | 0.005 | 0.004 |
| ***Lampropeltis abnorma*, *Lampropeltis annulata*** | **1,453** | **−0.320** | **0.102** | **<0.001** |
| ***Lampropeltis holbrooki*, *Lampropeltis nigra*** | **1,453** | **−0.405** | **0.163** | **<0.001** |
| *Lampropeltis holbrooki*, *Lampropeltis getula* | 1,453 | 0.034 | $4.41 \times 10^{-4}$ | 0.200 |
| *Lampropeltis splendida*, *Lampropeltis californiae* | 1,453 | −0.236 | 0.055 | <0.001 |
| *Lampropeltis getula*, *Lampropeltis californiae* | 1,453 | −0.311 | 0.096 | <0.001 |
| ***Lampropeltis rhombomaculata*, *Lampropeltis occipitolineata*** | **1,453** | **−0.384** | **0.147** | **<0.001** |
| *Lampropeltis occipitolineata*, *Lampropeltis calligaster* | 1,453 | −0.302 | 0.091 | <0.001 |
| *Lampropeltis calligaster*, *Lampropeltis extenuata* | 1,453 | 0.283 | 0.080 | <0.001 |
| *Lampropeltis californiae*, *Lampropeltis calligaster* | 1,453 | 0.177 | 0.031 | <0.001 |
| *Lampropeltis abnorma*, *Lampropeltis californiae* | 1,453 | 0.094 | 0.008 | <0.001 |
| *Lampropeltis abnorma*, *Cemophora coccinea* | 1,453 | 0.286 | 0.081 | <0.001 |
| *Rhinocheilus lecontei* Eastern, *Rhinocheilus lecontei* Western | 1,453 | 0.107 | 0.011 | <0.001 |
| *Cemophora coccinea*, *Rhinocheilus lecontei* Eastern | 1,453 | −0.028 | $1.14 \times 10^{-4}$ | 0.281 |
| *Arizona elegans* Western, *Arizona elegans* Eastern | 1,453 | 0.163 | 0.026 | <0.001 |
| ***Cemophora coccinea*, *Arizona elegans* Eastern** | **1,453** | **−0.395** | **0.156** | **<0.001** |
| *Pituophis catenifer annectens*, *Pituophis catenifer pumilus* | 1,453 | 0.076 | 0.005 | 0.004 |
| *Pituophis catenifer annectens*, *Pituophis vertebralis* | 1,453 | −0.125 | 0.015 | <0.001 |
| *Pituophis melanoleucus*, *Pituophis ruthveni* | 1,453 | 0.249 | 0.061 | <0.001 |
| *Pituophis melanoleucus*, *Pituophis catenifer sayi* | 1,453 | 0.193 | 0.037 | <0.001 |
| ***Pituophis catenifer annectens*, *Pituophis catenifer sayi*** | **1,453** | **−0.467** | **0.218** | **<0.001** |
| *Pituophis deppei*, *Pituophis lineaticollis* | 1,453 | −0.257 | 0.066 | <0.001 |
| ***Pituophis catenifer annectens*, *Pituophis deppei*** | **1,453** | **−0.364** | **0.132** | **<0.001** |
| ***Pantherophis obsoletus*, *Pantherophis bairdi*** | **1,453** | **−0.595** | **0.353** | **<0.001** |
| *Pantherophis quadrivittatus*, *Pantherophis alleghaniensis* | 1,453 | −0.069 | 0.004 | 0.008 |
| ***Pantherophis bairdi*, *Pantherophis alleghaniensis*** | **1,453** | **−0.535** | **0.286** | **<0.001** |
| *Pantherophis alleghaniensis*, *Pantherophis vulpinus* | 1,453 | 0.068 | 0.004 | 0.010 |
| ***Pantherophis emoryi*, *Pantherophis slowinskii*** | **1,453** | **0.502** | **0.251** | **<0.001** |
| *Pantherophis emoryi*, *Pantherophis guttatus* | 1,453 | −0.213 | 0.045 | <0.001 |
| ***Pantherophis alleghaniensis*, *Pantherophis emoryi*** | **1,453** | **−0.331** | **0.109** | **<0.001** |
| *Pituophis catenifer annectens*, *Pantherophis alleghaniensis* | 1,453 | 0.061 | 0.003 | 0.020 |
| ***Arizona elegans* Eastern, *Pantherophis alleghaniensis*** | **1,453** | **0.349** | **0.121** | **<0.001** |
| ***Bogertophis rosaliae*, *Bogertophis subocularis*** | **1,453** | **−0.387** | **0.149** | **<0.001** |
| *Bogertophis rosaliae*, *Pseudelaphe flavirufa* | 1,453 | −0.037 | $6.48 \times 10^{-4}$ | 0.164 |
| *Arizona elegans* Eastern, *Bogertophis rosaliae* | 1,453 | 0.232 | 0.053 | <0.001 |
| *Senticolis triaspis* Northern, *Senticolis triaspis* Southern | 1,453 | 0.198 | 0.039 | <0.001 |
| ***Arizona elegans* Eastern, *Senticolis triaspis* Northern** | **1,453** | **0.500** | **0.250** | **<0.001** |
| ***Oocatochus rufodorsatus*, *Coronella girondica*** | **1,453** | **−0.455** | **0.206** | **<0.001** |
| *Elaphe carinata*, *Elaphe dione* | 1,453 | −0.145 | 0.020 | <0.001 |
| *Elaphe climacephora*, *Elaphe carinata* | 1,453 | 0.106 | 0.010 | <0.001 |
| *Coronella girondica*, *Elaphe carinata* | 1,453 | 0.176 | 0.030 | <0.001 |
| ***Arizona elegans* Eastern, *Coronella girondica*** | **1,453** | **−0.588** | **0.345** | **<0.001** |

[a] MRCA denotes the most recent common ancestor. The gene concordance factor (gCF) is the fraction of complete 57-taxon 10-kb trees in an interval that contain the branch.

[b] Each of the $N$ intervals has at least 16 complete trees. The mean includes all indexed 10-kb windows, even those without a complete tree. Any missing rate excludes the interval (Table S6).

[c] Each interval has equal weight. $P$ tests for a zero slope (two-sided ordinary least squares with an intercept, unadjusted). Bold rows indicate strong associations based on unrounded adjusted $R^2 \geq 0.10$ and $P \leq 0.01$.
