## Supplementary Figures for "Hybridization and Recombination Shape a Mosaic Phylogenetic History in New World Ratsnakes (Serpentes: Colubridae: Lampropeltini)"

**Figure S1** – Comparison of species trees inferred from 10-kb genomic windows and gene regions.

**Figure S2** – Genome-wide gene concordance factors for the internal branches of the 10-kb window species tree.

**Figure S3** – Branches where the 1-Mb gene concordance factor was strongly associated with the mean number of parsimony-informative sites.

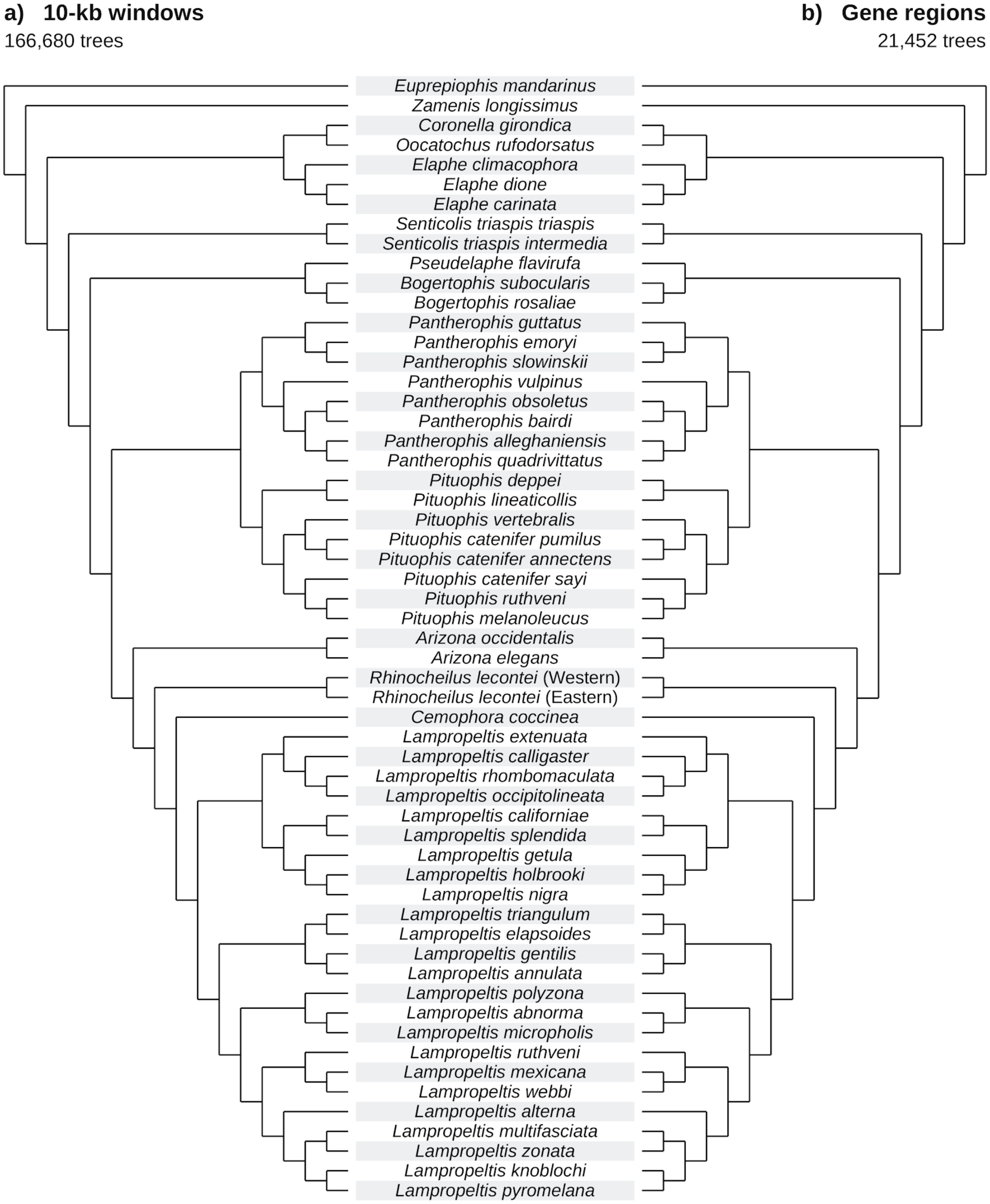


**Figure S1.** ASTRAL cladograms inferred from **a)** 166,680 trees for 10-kb windows and **b)** 21,452 gene-region trees. Both analyses recovered the same topology for 57 taxa, with a local posterior probability of 1 for each of the 54 internal branches. Branch lengths are not shown.

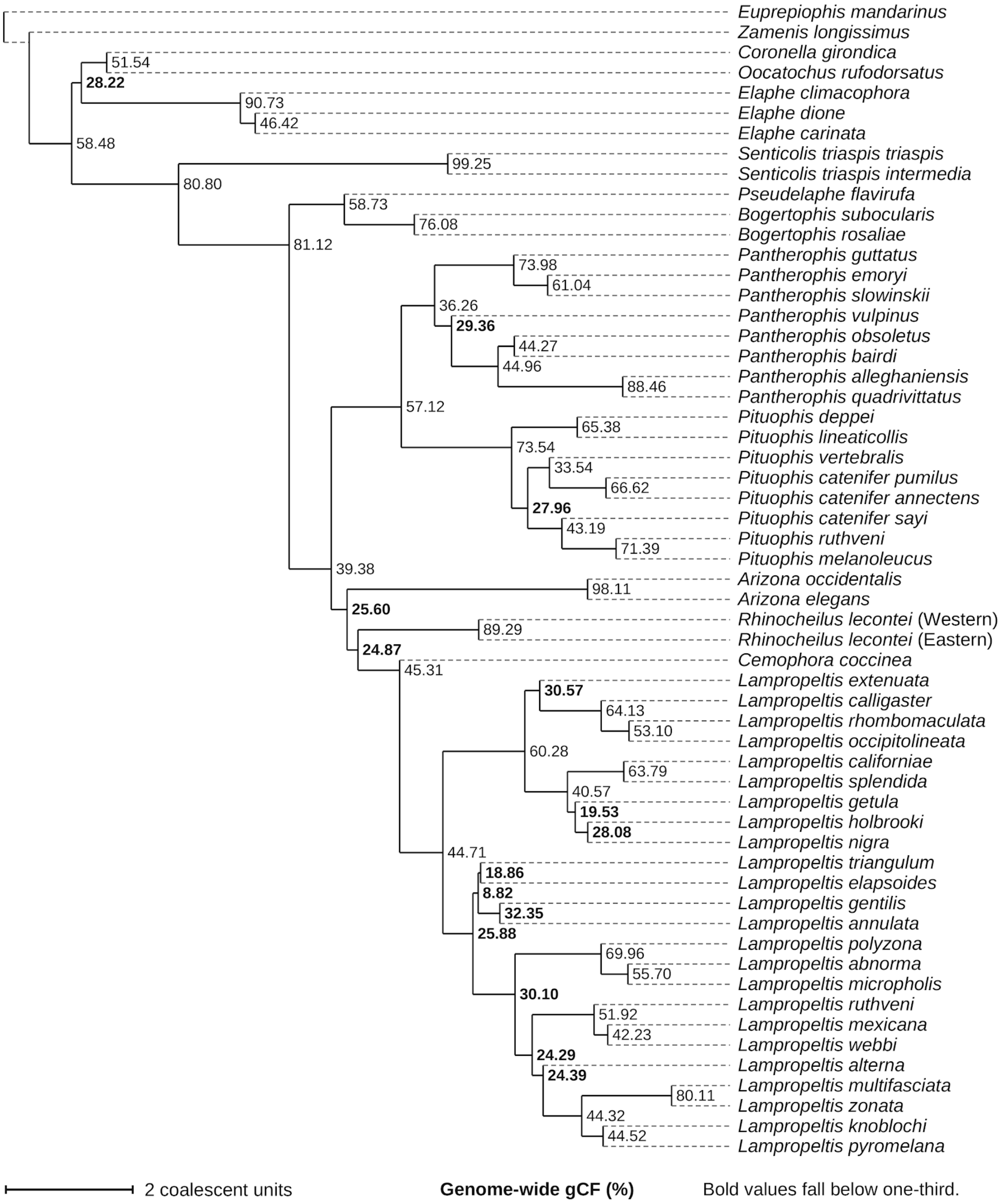


**Figure S2.** Genome-wide gene concordance factors (gCFs) for the 10-kb window species tree. For each branch, gCF is the percentage of decisive trees that contain that branch. The analysis included 123,060 trees with complete taxon sampling. Bold values mark the 15 of 54 branches with gCF below one-third. Internal branch lengths are in coalescent units. Dashed branches lack length estimates.

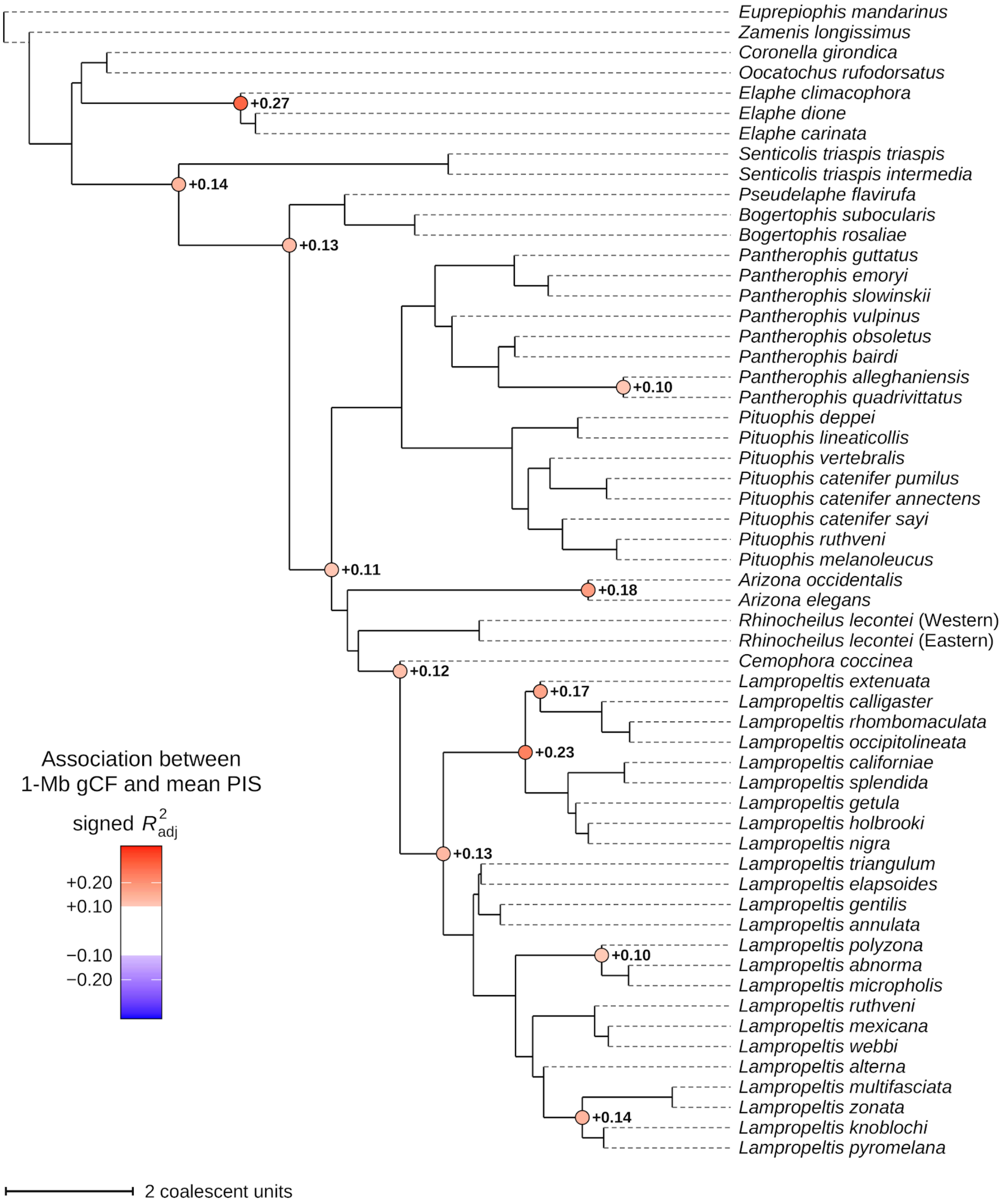



**Figure S3.** Association between 1-Mb gene concordance factor (gCF) and mean parsimony-informative site count (PIS). Circles mark the 12 branches with a strong association (adjusted $R^2 \geq 0.10$ and $P < 0.01$). Labels and colors show adjusted $R^2$ with the sign of Pearson’s $r$. All 12 associations were positive. Each regression used 1,684 intervals (Table S11). Internal branch lengths are in coalescent units. Dashed branches lack length estimates.
